# Investigating mechanisms of Wheat (*Triticum aestivum* L.) root perception of neighbouring Blackgrass (*Alopecurus myosuroides* Huds.) plants

**DOI:** 10.64898/2026.12.18.772241

**Authors:** Denis F. Sfrangeu, Saoirse R. Tracy, Stéphanie M. Swarbreck

## Abstract

Herbicide-resistant blackgrass (*Alopecurus myosuroides* Huds.) is a persistent threat to wheat (*Triticum aestivum* L.) production, yet the mechanisms underpinning wheat-blackgrass interactions, particularly belowground, remain poorly characterised. Here, root-to-root interactions between wheat and blackgrass were investigated in field and pot experiments. In the field, varietal differences in potential blackgrass suppression emerged only under direct drilling and optimal N conditions where blackgrass biomass was highest, and biomass was 75% lower in plots with wheat line S0699 compared to those with S0678, suggesting differential suppression. Consistent with genotype-dependent responses, S0699 exhibited reduced root development under blackgrass presence while S0678 was unaffected, indicating that genotypes perceiving blackgrass might strongly suppress blackgrass, and that field suppression and root-level tolerance are not concordant across genotypes. Transcriptomic analysis revealed that the presence of blackgrass can affect the expression of many genes in wheat lateral roots, though the number of genes affected is much lower than those regulated by nutrient availability exerted a dominant effect on the wheat lateral root transcriptome. Blackgrass induced a three-fold greater transcriptional response under optimal N compared to low N, consistent with the hypothesis that wheat plants are more sensitive to blackgrass competition under optimal N level. Nitrate transporters and weed-interference genes including *TaSnRK1.2* were differentially regulated. However, blackgrass presence increased, rather than reduced, residual nitrate, indicating that blackgrass does not deplete nitrate but may interfere directly with nitrate uptake or sensing in wheat roots. These findings identify condition-dependent varietal suppression and nitrate uptake interference as bases for developing weed-resilient wheat varieties.

## Introduction

Blackgrass (*Alopecurus myosuroides* Huds.) is a major grassweed threatening cereal production in Northern Europe. Controlling blackgrass has become more difficult since herbicide resistance has developed in many populations (Moss et al., 2007). Therefore, it is increasingly important to identify and develop alternative control or management methods (Moss & Lutman, 2013; Moss, 2019). While many control methods focus on suppressing the weed itself, selecting competitive wheat (*Triticum aestivum* L.) varieties capable of either tolerating or suppressing blackgrass remains an unexplored avenue (Andrew et al., 2015), except for allelopathic varieties. The discovery that wheat residue extracts exhibit phytotoxicity towards other grasses (Guenzi & McCalla, 1962) has sparked interest in wheat root allelochemicals (Bertholdsson, 2012; Hickman et al., 2025; Hoad et al., 2012; Khamare et al., 2022; Wu et al., 1998; 2001; 2008; Yoneyama & Bennett, 2024). However, the practical application of allelopathy in blackgrass control has been limited due to significant drawbacks, including a 9% reduction in grain yield in highly allelopathic wheat lines (Bertholdsson, 2010), and the phytotoxicity of wheat residues to subsequent crops in rotation systems (Fragasso et al., 2013). Thus, alternative biological management methods with little or no yield penalty and a lesser environmental impact must be explored. Selecting wheat varieties that are more tolerant to the presence of blackgrass, i.e. would exhibit a lower yield reduction in the presence of blackgrass, would be advantageous, especially when cultivated as part of an integrated weed management strategy.

Our understanding of how plants interact with each other both above and belowground has deepened over the years and can inform on weed management strategies. For example, it is now understood that mechanical stimulation precedes the perception of changes in light quality associated with the presence of a neighbouring plant (e.g. Red:Far-Red, R:FR ratio) (de Wit et al., 2012). Belowground, competition for nutrients is not the only driver and perception of exudates can also affect root growth (Schenk, 2006). However, some of these interactions tend to be species-specific (Armas & Pugnaire, 2011). Root-to-root interactions between wheat and blackgrass are mediated by multiple mechanisms, including early signalling cues and resource competition. Early signalling cues involve altered light quality (e.g., reduced R:FR ratios), volatile organic compounds, and root exudates which trigger stress responses in wheat and can suppress growth even before direct resource competition occurs (de Wit et al., 2012). Additionally, blackgrass exhibits aggressive root growth, often dominating belowground resources and outcompeting wheat (Clark et al., 2025). Chemical interference also plays a role, as wheat root exudates, particularly benzoxazinoids, have been shown to inhibit blackgrass seedling growth, though their efficacy varies among wheat genotypes (Hickman et al., 2025). Under high-nutrient (HN) conditions, wheat lateral roots (LRs) are reduced in the presence of blackgrass, conversely, under low-nutrient (LN) conditions, wheat LRs are not affected by blackgrass. This suggests that the nutrient signal override the effect of blackgrass or response of wheat, and ultimately the limited nutrient availability reduces the competitive advantage of blackgrass roots (Finch et al., 2017).

The outcome of root-to-root interactions between wheat and blackgrass is highly genotype-dependent (Andrew et al., 2015; Lutman et al., 2013). Wheat varieties respond differently to blackgrass, either by tolerating its presence with minimal yield reduction, or by suppressing its biomass (Hickman et al., 2025; Mwendwa et al., 2020).

Transcriptomic analyses have provided further insights into crop-weed interactions. Weed-interference genes, such as *SUCROSE NON-FERMENTING RELATED KINASE1* (*SnRK1*), have been identified as differentially expressed in crops like corn, soybean, and *Arabidopsis* under weed pressure (Horvath et al., 2015; 2019). *SnRK1*, a key regulator of the Target of Rapamycin (TOR) kinase complex, modulates the balance between plant defence and growth, with its up-regulation associated with nutrient transport induction and oxidative stress responses under low R:FR light conditions (Horvath et al., 2023). In wheat, *SnRK1* homologues mediate (a)biotic stress responses, including nutrient starvation and oxidative stress (Jiang et al., 2022), which are relevant to wheat-blackgrass competition.

To gain further molecular mechanistic insights into root-to-root interactions between wheat and blackgrass, a series of experiments were conducted at the field, physiological, molecular, and biochemical levels. The aim of these experiments was to test the following hypotheses: (i) the outcome of wheat-blackgrass interactions is dependent on wheat varieties (ii) the wheat lateral root transcriptomic response to blackgrass presence is stronger under HN conditions, compared to LN conditions; (iii) blackgrass presence is perceived by wheat roots through changes in nitrate availability of the growth media.

## Results

### Wheat varietal differences in blackgrass biomass in the field emerged only under direct drill and optimal nitrogen rate

Differences in blackgrass suppression among 14 commercial and pre-breeding wheat lines were assessed in a field trial under two tillage regimes (deep non-inversion and direct drill) and two nitrogen rates (low N: 50 kg ha^−1^; optimal N: 220 kg ha^−1^). In each plot, blackgrass plants were counted, collected, dried and weighed. Total aboveground blackgrass biomass (dry weight) was strongly correlated with tiller number (R^2^ = 0.99, *p* < 1.02 × 10^−141^) and density (R^2^ = 0.89, *p* < 4.7 × 10^−60^), and thus, blackgrass biomass data was used as the sole response variable in all subsequent analyses.

Tillage exerted a significant effect on blackgrass biomass (Type II Wald x^2^ = 171.9, df = 1, *p* < 0.001; Figure 1D), with significantly lower biomass under deep non-inversion tillage compared to direct drill (Figure 1B). N rate exerted a similar effect (Type II Wald x^2^ = 4.5, df = 1, *p* = 0.03), with significantly lower biomass at the low N rate than optimal N rate (Figure 1C).

**FIGURE 1.**
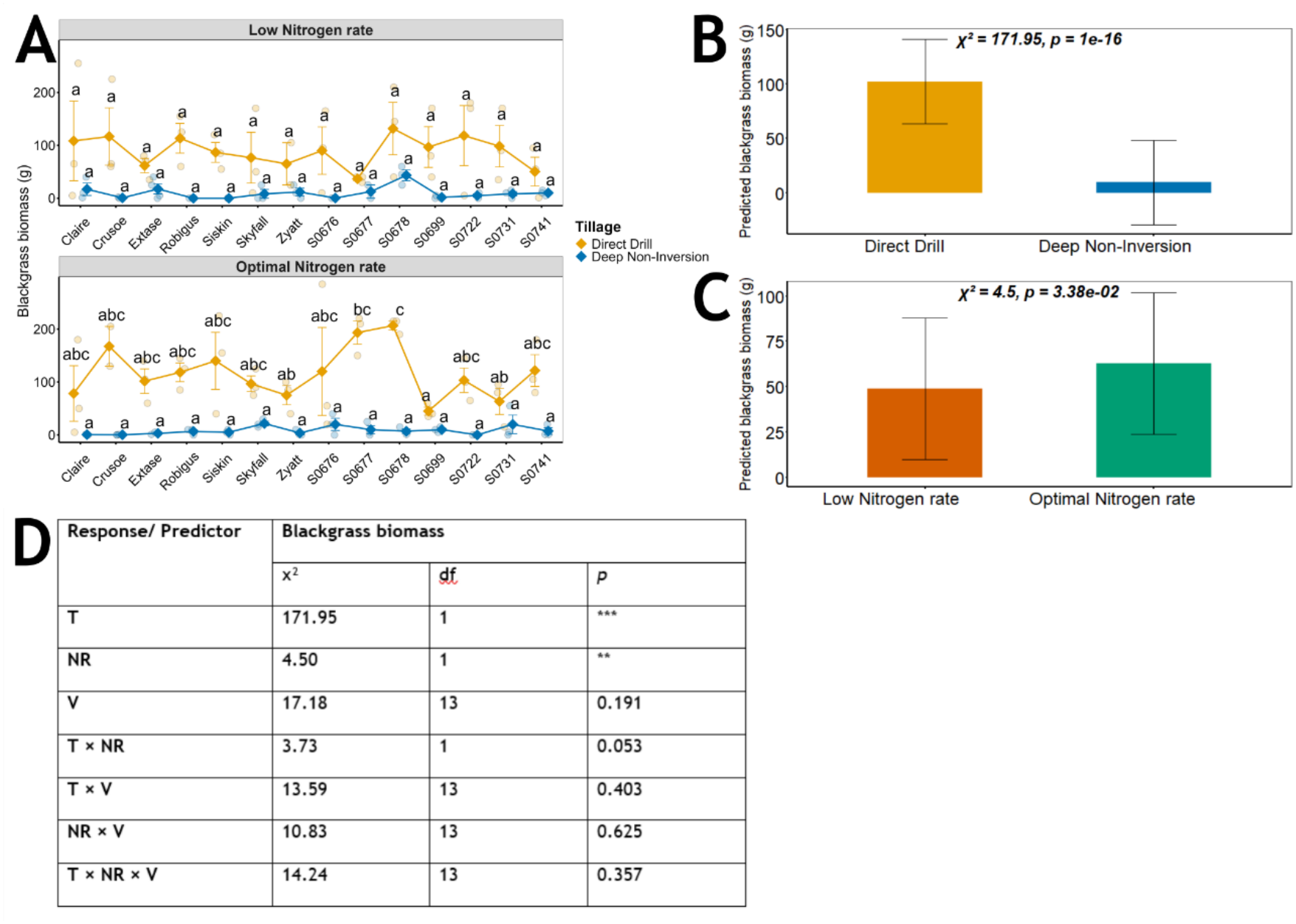
BLACKGRASS BIOMASS IN THE FIELD IS AFFECTED BY TILLAGE, NITROGEN RATE AND WHEAT VARIETY, BUT ONLY UNDER HIGH WEED PRESSURE. A – DIFFERENCES IN BLACKGRASS BIOMASS SUPPRESSION AMONG 14 WHEAT VARIETIES; RAW POINTS WITH MODEL-BASED MEANS ± SE; LETTERS INDICATE SIDAK-ADJUSTED CLD GROUPINGS (EMMEANS, Α = 0.05), WHERE MEANS WITHOUT A COMMON LETTER DIFFER SIGNIFICANTLY. B AND C – PREDICTED DIFFERENCES IN BLACKGRASS BIOMASS SUPPRESSION BETWEEN TILLAGE TYPES AND NITROGEN RATES, RESPECTIVELY (PAIRWISE TWO SAMPLES UNPAIRED TEST P < 0.05). D - ANALYSIS OF DEVIANCE (TYPE II WALD X2 TEST) FOR BLACKGRASS BIOMASS. TILLAGE (T), NITROGEN RATE (NR), WHEAT VARIETY (V), AS WELL AS THEIR INTERACTIONS (T × NR, T × V, NR × V, AND T × NR × V) WERE ASSESSED AT P < 0.05. CHI-SQUARED (X2), AND DEGREES OF FREEDOM (DF) ARE LISTED, WITH SIGNIFICANT P VALUES REPRESENTED BY * (0.001 = ‘ *** ‘, 0.01 = ‘ ** ‘, 0.05 = ‘ * ‘), WHILE NON-SIGNIFICANT ONES ARE SHOWN IN P-FORMAT.

Under direct drill and optimal N rate, where blackgrass biomass was highest, variation among wheat varieties was also greatest and significant differences could be detected. Blackgrass biomass was contrasting in plots where wheat lines S0678 and S0699 were sown, with the latter reducing biomass by 75% compared to the former. In contrast, when N rate was low, biomass was similar across all 14 varieties under both tillage regimes (Figure 1A). This pattern suggests that varietal differences in blackgrass biomass suppression may become apparent only when N is not limiting, soil disturbance minimal and blackgrass biomass high. To determine whether the effect of variety was conditional on the treatment combination, joint tests of the variety effect were conducted separately within each tillage × N rate cell. The effect of variety was significant under direct drill and optimal N rate (F_13, 104.9_ = 2.83, *p* = 0.0016), whereas it was not significant under direct drill and low N rate (F_13, 103.0_ = 1.14, *p* = 0.34), deep non-inversion and optimal N rate (F_13, 103.0_ = 0.15, *p* > 0.99), or deep non-inversion and low N rate (F_13, 103.0_ = 0.07, *p* > 0.99). Tukey-adjusted pairwise comparisons were consistent with this pattern: varieties separated into distinct groups only under direct drill and optimal N rate, whereas all varieties shared a common group in the remaining treatment combinations (Figure 1A). The non-significant overall effect of variety and N rate × variety, therefore, reflect the averaging of a variety effect that was expressed in only one of the four treatment combinations. These findings support the hypothesis that there are varietal differences in blackgrass suppression, albeit these differences are more evident under direct drill and optimal N rate conditions.

### S0699 exhibited a stronger root responses to neighbours compared to S0678 and Hereward

Next, we tested the hypothesis that varietal differences in blackgrass suppression in the field is an indication of varietal differences in wheat’s root response to blackgrass presence at a small scale. Given the contrasting effect of wheat lines S0678 and S0699 on blackgrass in the field, these lines, together with Hereward (as previously tested in Finch et al. (2017)), were grown in semi-hydroponics under HN and three neighbouring setups: wheat alone, wheat-wheat, and wheat-blackgrass. After 10-days of co-cultivation, wheat root images were captured and analysed.

Wheat varieties exhibited differences in root traits such as total root length (Type II Wald x^2^ = 46.33, df = 2, *p* < 0.001), lateral root length (x^2^ = 51.24, df = 2, *p* < 0.001), average root diameter (x^2^ = 111.86, df = 2, *p* < 0.001) and root surface area (x^2^ = 97.11, df = 2, *p* < 0.001). However, other traits including seminal root length (x^2^ = 4.51, df = 2, *p* = 0.10), root depth (x^2^ = 2.46, df = 2, *p* = 0.29), maximum root width (x^2^ = 3.02, df = 2, *p* = 0.22), and seminal root number (x^2^ = 4.49, df = 2, *p* = 0.11), were not significantly different amongst varieties. These differences in root architecture were however dependent on the setup.

When grown alone, the different lines showed contrasting root traits. S0678 total root length was overall 35% and 40% lower compared to Hereward (Sidak HSD p < 0.001) and S0699 (p < 0.001; Figure 2), respectively. The same pattern was observed for lateral root length, with S0678 exhibiting a 42% reduction compared to Hereward (p < 0.001) and a 55% reduction compared to S0699 (p < 0.001). Overall, this resulted in a lower root surface area compared to Hereward (43%, p < 0.001), and S0699 (45%, p < 0.001). Hereward root surface area was 17% higher than in S0699 (p < 0.05).

**FIGURE 2.**
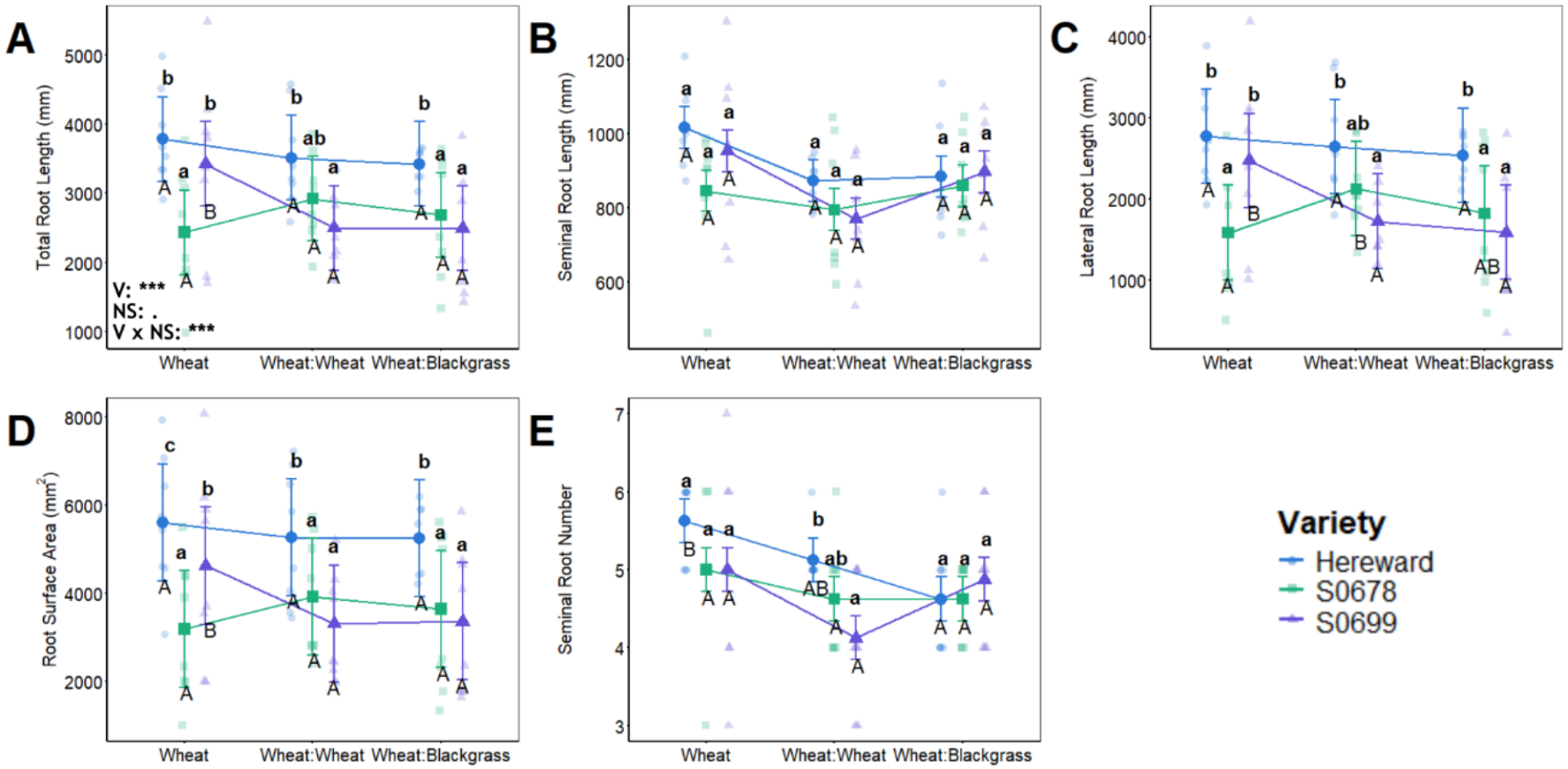
WHEAT ROOT SYSTEM ARCHITECTURE IS AFFECTED BY THE PRESENCE OF NEIGBOURING BLACKGRASS IN A VARIETY DEPENDENT MANNER, WITH S0699 SHOWING THE STRONGEST ROOT RESPONSE TO BLACKGRASS. NEIGHBOURING SETUPS WERE WHEAT ALONE, WHEAT:WHEAT, AND WHEAT:BLACKGRASS, WHILE VARIETIES WERE HEREWARD, S0678, AND S0699. DATA ARE SHOWN AS RAW POINTS (EIGHT SAMPLES PER VARIETY PER SETUP ACROSS TWO EXPERIMENTAL REPETITIONS), MEANS ARE ESTIMATED MARGINAL MEANS, AND ± STANDARD ERROR. ANALYSIS OF DEVIANCE RESULTS INCLUDE P-VALUES (0.001 = “ *** “, 0.01 = “ ** “, 0.05 = “ * “, 0.1 = “ . “, 1 = “ NS “ (NON-SIGNIFICANT)). LOWERCASE LETTERS SHOW COMPACT LETTER DISPLAYS (CLD) FROM SIDAK-ADJUSTED PAIRWISE COMPARISONS (Α = 0.05) OF VARIETIES WITHIN EACH SETUP; UPPERCASE LETTERS COMPARE SETUPS WITHIN EACH VARIETY. MEANS SHARING A LETTER DO NOT DIFFER SIGNIFICANTLY. A – TOTAL ROOT LENGTH; B – SEMINAL ROOT LENGTH; C – LATERAL ROOT LENGTH; D – ROOT SURFACE AREA; AND E – SEMINAL ROOT NUMBER.

When grown alongside another wheat, these varietal differences were not maintained. For example, Hereward total root length was 29% higher compared to S0699 (p < 0.001), including a 35% increase in lateral root length compared to S0699 (p < 0.001, Figure 2). Similarly, in the presence of blackgrass, Hereward exhibited a 22% and 27% increase in total root length compared to S0678 (p < 0.05) and S0699 (p < 0.01), a 28% and 37% increase in lateral root length compared to S0678 (p < 0.01) and S0699 (p < 0.001), as well as a 31% and 36% increase in root surface area compared to S0678 (p < 0.001) and S0699 (p < 0.001; Figure 2). Hereward exhibited a larger root diameter than S0678 and S0699, regardless of neighbour presence (Supplementary Figure 1C). These findings suggest that the presence of a neighbour affects root system architecture, except for the root diameter, in a variety-dependent manner.

The presence of a neighbouring plant exerted significant effects on the wheat root system architecture. In Hereward, blackgrass reduced seminal root number by 17% (Sidak HSD, *p* < 0.05; Figure 2E), with no significant effect on any other root trait (Figure 2). The root system of S0678 was largely unaffected by either neighbour, except for a 33% increase in lateral root length under a wheat neighbour (p < 0.05; Figure 2C). In contrast, S0699 exhibited the strongest root response to neighbours: both wheat and blackgrass reduced its total root length by 27% (p < 0.01, and p < 0.001; Figure 2A), lateral root length by 30% and 36% (p < 0.01 and p < 0.001; Figure 2C); and root surface area by 28% and 27% (*p* < 0.01; Figure 2D), relative to S0699 grown alone. This suggests that S0699 is more susceptible to neighbouring plants as early as at 10-days of age, whereas S0678 and Hereward are more tolerant to the presence of neighbours than S0699 in semi-hydroponic HN conditions.

### A blackgrass neighbour affects wheat lateral root transcriptome, but not as strongly as nutrient deficiency

Wheat LRs length has been found to be affected by the presence of blackgrass in artificial gel media (Finch et al., 2017). Here, we investigated the effect of blackgrass on Hereward’s LRs transcriptome using RNA-seq, testing the overall hypothesis that its effect would be stronger under HN than LN conditions and with the aim of gaining a deeper understanding of the interaction. Wheat plants were grown on HN and LN gel media, either alone (W1) or neighboured by blackgrass (WBg), using the growth system described in Finch et al. (2017), and were harvested at 11-days of co-cultivation.

In a PCA of the top 300 differentially expressed genes (DEGs), samples from HN-WBg (high-nutrient, wheat-blackgrass), LN-WBg (low-nutrient, wheat-blackgrass), and LN-W1 (low-nutrient, wheat alone) each formed distinct clusters, with PC1 and PC2 explaining 42.05% and 18.82% of the variance, respectively. Samples from the HN-W1 (high-nutrient, wheat alone) group, however, were spread across the PCA plot and did not cluster with any other group (Figure 3A). These findings suggest that, overall, the nutrient treatment exerts a stronger impact on transcription levels than the neighbouring setup.

**FIGURE 3.**
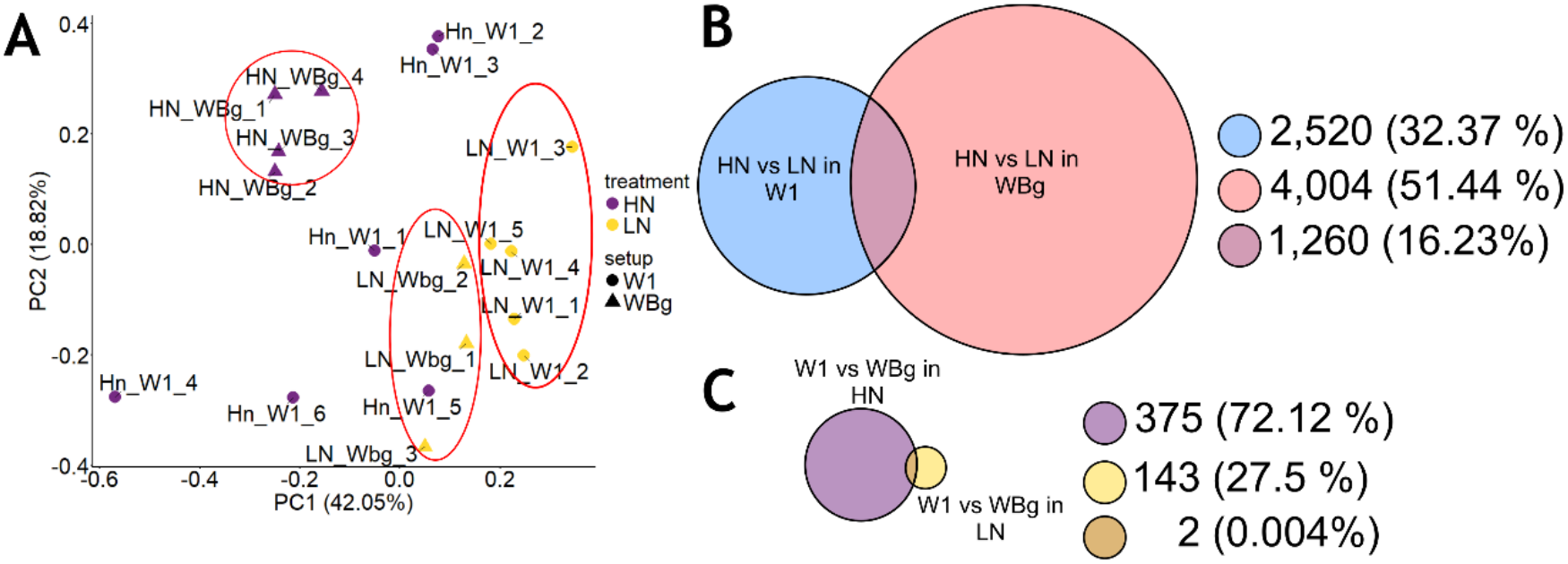
THE NUTRIENT TREATMENT EXERTED A STRONGER IMPACT ON THE TRANSCRIPTOME OF WHEAT LATERAL ROOTS COMPARED TO THE PRESENCE OF A BLACKGRASS NEIGHBOUR. A -PRINCIPAL COMPONENT ANALYSIS, WHERE BIOLOGICAL REPLICATES OF EACH TREATMENT (LOW NUTRIENT WHEAT-BLACKGRASS, LN-WBG; 3 SAMPLES; HIGH NUTRIENT WHEAT-BLACKGRASS, HN-WBG; 4 SAMPLES; HIGH NUTRIENT WHEAT ALONE, HN-W1; 6 SAMPLES; AND LOW NUTRIENT WHEAT ALONE, LN-W1; 5 SAMPLES) FORM 3 CLUSTERS, WHILE THE HN-W1 CLUSTER IS WIDER SPREAD. PC1 AND PC2 ACCOUNT FOR 42% AND 18%, RESPECTIVELY, OF THE TOTAL VARIANCE. B AND C - CO-EXPRESSION ANALYSIS OF DEGS (P_ADJ_ < 0.05 AND |LOG_2_FC| > 1) IN W1, WBG, AND CO-EXPRESSED, CO-EXPRESSION ANALYSIS OF DEGS IN HN, LN, AND CO-EXPRESSED, RESPECTIVELY.

A total of 2,520 genes were differentially regulated due to the nutrient treatment in wheat alone, whereas only 375 genes were differentially regulated due to the presence of blackgrass. These findings support the hypothesis that the effect of the nutrient treatment on the wheat LR transcriptome is stronger than that of the neighbouring setup. Among the DEGs under HN vs LN conditions, 2,520 genes (32.4%) were uniquely regulated to wheat alone (W1), 4,004 genes (51.4%) to wheat in the presence of blackgrass (WBg), and 1,260 DEGs (16.2%) were regulated in both WBg and W1 setups (Figure 3B). When considering W1 vs WBg conditions, 375 genes (72.12%) were uniquely differentially expressed under HN treatment, whereas only 143 genes (27.5%) were differentially expressed under LN treatment, with 2 genes found in both HN and LN treatments (0.004%; Figure 3C).

### Blackgrass presence leads to a differential expression of disease resistance genes

To determine the biological significance of the identified DEGs, gene ontology (GO) analysis was conducted, focusing on biological processes (BP) and molecular functions (MF). Many up-regulated genes under HN vs LN in the W1 setup were involved in inorganic ion transport [GO:0015698], response to nitrate [GO:0010167], and reactive Nitrogen species metabolic process [GO:2001057]. Down-regulated genes were involved in modified amino acid metabolic process [GO:0006575], amide metabolic process [GO:0043603], and sulfur compound metabolic process [GO:0006790]. This is consistent with a plant’s response to increased nutrient levels. Many of the up-regulated genes under HN vs LN in the WBg setup were involved in phosphorus metabolic process [GO:0006793], inorganic anion transport [GO:0015698], response to biotic stimulus [GO:0009607], interspecies interaction between organisms [GO:0044419], macromolecule modification [GO:0043412], and response to external stimulus [GO:0009605]. Many of the up-regulated genes that were differentially expressed exclusively in the WBg setup were involved in phosphorus metabolic processes and macromolecule modification, suggesting that blackgrass presence promotes such biological processes (Figure 4A). Down-regulated genes were involved in modified amino acid metabolic process [GO:0006575], amide metabolic process [GO:0043603], sulfur compound metabolic process [GO:0006790], and response to chemical [GO:0042221]. The topmost inhibited biological processes under HN vs LN were identical, irrespective of W1 or WBg setup. This indicates that, although there are similarities in the response of wheat and wheat neighboured by blackgrass to varied nutrient levels, the expression rate of these responses is generally reduced.

**FIGURE 4.**
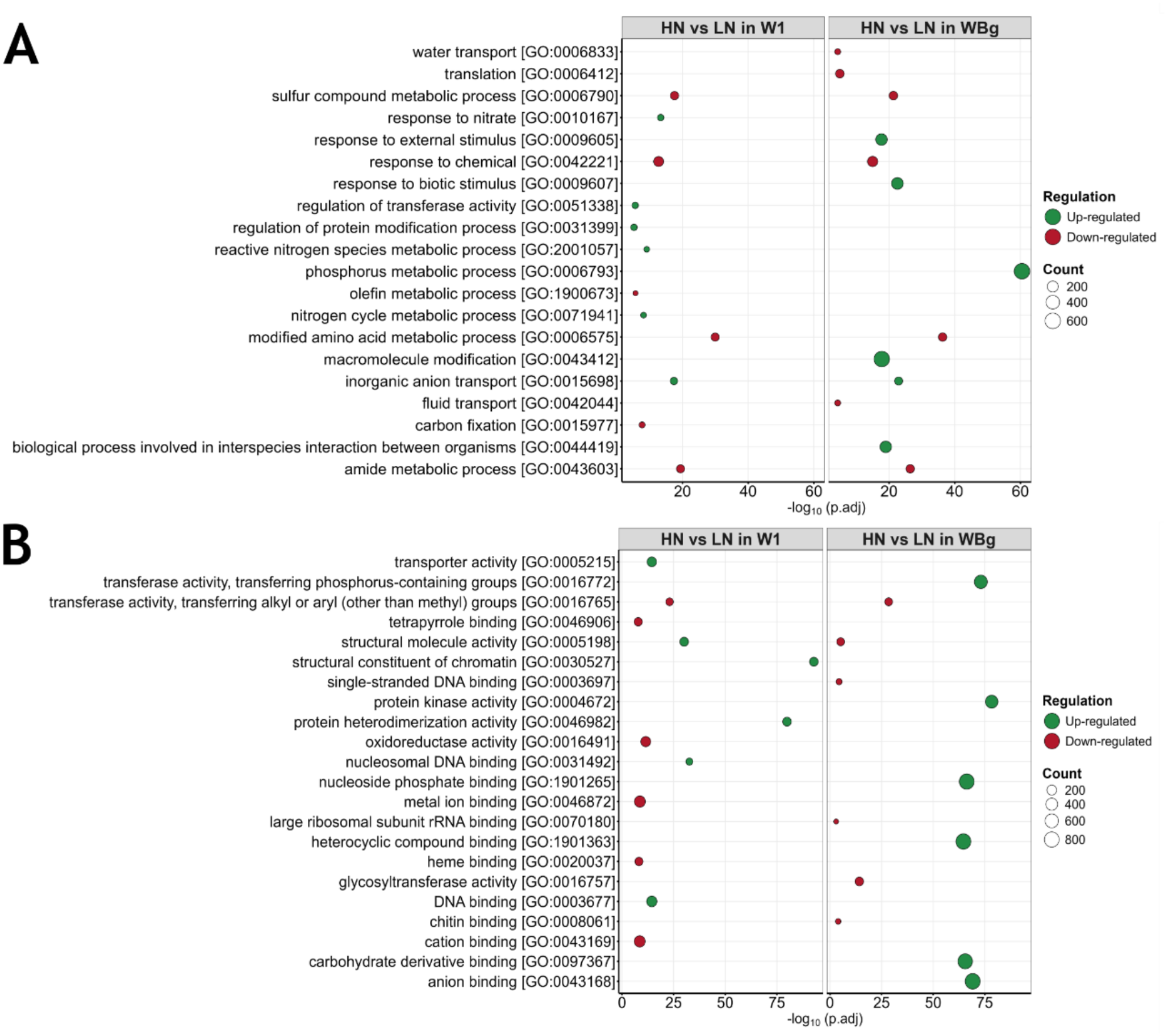
BLACKGRASS PRESENCE INDUCED DIFFERENTIAL GENE EXPRESSION IN WHEAT LATERAL ROOTS. A - GO:BP (BIOLOGICAL PROCESS) TERM ENRICHMENT ANALYSIS FOR DEGS IN W1 (LEFT) AND WBG (RIGHT) SETUPS. B – GO:MF (MOLECULAR FUNCTION) TERM ENRICHMENT ANALYSIS FOR DEGS IN W1 (LEFT) AND WBG (RIGHT) SETUPS. TOP 6 BP/MF TERMS SORTED BY SIGNIFICANCE (-LOG_10_(P_ADJ_)) FOR UP-REGULATED (DARK GREEN) AND DOWN-REGULATED (DARK RED) GENES. X-AXIS REPRESENTS SIGNIFICANCE, Y-AXIS REPRESENTS GO TERM LABEL AND ID, AND BUBBLE SIZE REPRESENTS DEG COUNT.

Subsequently, the term enrichment of molecular functions of identified DEGs was analysed. The up-regulated genes under HN vs LN in the WBg setup were involved in protein kinase activity [GO:0004672], transferase activity, transferring phosphorus-containing groups [GO:0016772], anion binding [GO:0043168], nucleoside phosphate binding [GO:1901265], and carbohydrate derivative binding [GO:0097367]. The down-regulated genes were involved in transferase activity, transferring alkyl or aryl (other than methyl) groups [GO:0016765], glycosyltransferase activity [GO:0016757], and structural molecule activity [GO:0005198] (Figure 4B).

The genes that were differentially regulated under HN vs LN exclusively in the presence of blackgrass included three similar biological processes: biotic stimulus [GO:0009607], response to external stimulus [GO:0009605], and interspecies interaction between organisms [GO:0044419]. Therefore, Group 1 was established, consisting of common and unique genes among them. Group 1 comprised of 258 genes which exhibited strong and contrasting transcription level differences in the presence of blackgrass, with low transcription levels under HN and high transcription levels under LN conditions (Supplementary Figure 2). To further characterise these genes, additional gene information was extracted from the NCBI Gene database. From the total of 258 genes, only 193 were retrievable, and most genes were characterised as disease-related (92/193), including disease resistance gene analogues (RGA) family (41/193), Pik allele family (19/193), disease resistance to *Pseudomonas syringae pv. maculicola* (RPM) family (10/193), recognition of *Peronospora parisitica* (RPP) family (3/193), but also response to pathogens (or pathogenesis) related (10/193). These findings suggest that upon perception of blackgrass, disease resistance genes are activated.

The other genes were characterised as G-type lectin S-receptor-like serine/threonine-protein kinase (26/193), L-type lectin-domain containing receptor kinase (22/193), putative receptor protein kinase ZmPK1 (10/193), receptor-like serine/threonine-protein kinase (9/193), or uncharacterised (14/193). Differential expression in response to blackgrass under HN conditions was identified in 57/258 genes (Supplementary Table 1).

#### Weed-interference gene, TaSnRK1, was differentially regulated due to the presence of blackgrass exclusively under HN conditions

The expression levels of *SnRK1*, previously identified as weed-interference genes (Horvath et al., 2023), were explored in the wheat-blackgrass RNA-seq dataset. Given the conserved nature of *SnRK1,* which can be found in *Arabidopsis,* soybean, and maize, it was hypothesised that wheat *SnRK1* (*TaSnRK1*) would also be differentially expressed to blackgrass presence. In wheat, 21 genes were identified belonging to the *SnRK1* family, of which 12 were identified in the RNA-seq dataset. *TaSnRK1.2* (*TaSnRK1.2-B* and *TaSnRK1.2-D*) was down-regulated in the presence of blackgrass, exclusively under HN conditions (Figure 5). This result supports our hypothesis that *TaSnRK1.2* is a weed-interference gene.

**FIGURE 5.**
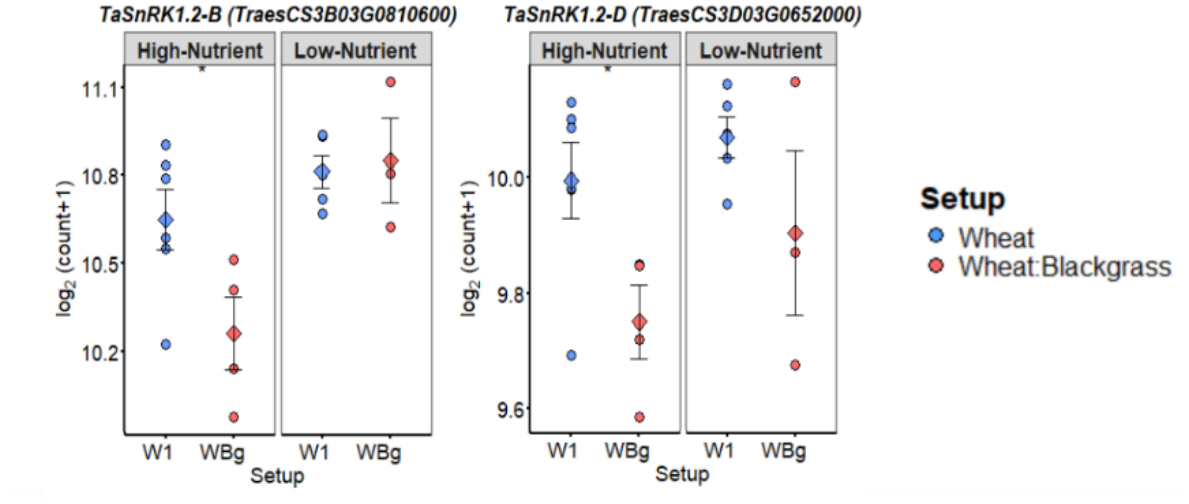
TASNRK1.2 AS PUTATIVE INDICATOR OF BLACKGRASS PRESENCE. NORMALISED COUNTS EXPRESSED AS LOG_2_(COUNT+1), WITH STUDENT’S T-TEST CALCULATED BETWEEN W1 (BLUE) AND WBG (RED) SAMPLES UNDER HIGH-NUTRIENT (HN) AND LOW-NUTRIENT (LN) CONDITIONS. NUMBER OF SAMPLES WAS 6 HN W1, 4 LN W1, 5 HN WBG, 3 LN WBG.

#### Nitrate transporters were also differentially regulated in the presence of blackgrass exclusively under HN conditions

It was hypothesised that blackgrass presence reduces the nitrate availability in the growth media through direct uptake, and that wheat responds to this depletion at the transcription level. Specifically, if blackgrass presence lowers the medium’s nitrate, the expression of nitrate transporter genes in wheat LRs may be affected. Therefore, the expression levels of genes involved in nitrate transport were investigated. Wheat *NITRATE TRANSPORTER* genes comprised 321 members of the *NITRATE TRANSPORTER PEPTIDE* family (*TaNPF*, formerly *NRT1*; (Wang et al., 2020)) and 49 members of the *NRT2* family (Deng et al., 2023). Of these, 281 and 20, respectively, were detected in our RNA-seq dataset, with most *TaNPF* and *NRT2* genes exhibiting high transcripts levels under LN conditions, irrespective of blackgrass presence (Supplementary Figure 3A and B). In the presence of blackgrass, 4 *TaNPF* genes (*TaNPF8.6D, TaNPF8.10A, TaNPF8.10B,* and *TaNPF8.10D*) were down-regulated and 8 *TaNPF* genes were up-regulated (*TaNPF3.2A, TaNPF5.9A, TaNPF5.9D, TaNPF6.1B, TaNPF8.19A, TaNPF8.19B, TaNPF8.19D,* and *TaNPF8*.*22A*) exclusively under HN conditions (Figure 6). This was not the case for *TaNRT2* genes: no differences in expression levels between W1 and WBg were detected under either HN or LN conditions. However, 4 *TaNRT2* genes (*TaNRT2-3A, TaNRT2-3D, TaNRT2-6;dB and TaNRT2-6;dD*) exhibited higher expression levels under LN compared to HN conditions when wheat was grown alone, while only *TaNRT2-6;dB* exhibited higher expression level when wheat was neighboured by blackgrass (Supplementary Figure 4).

**FIGURE 6.**
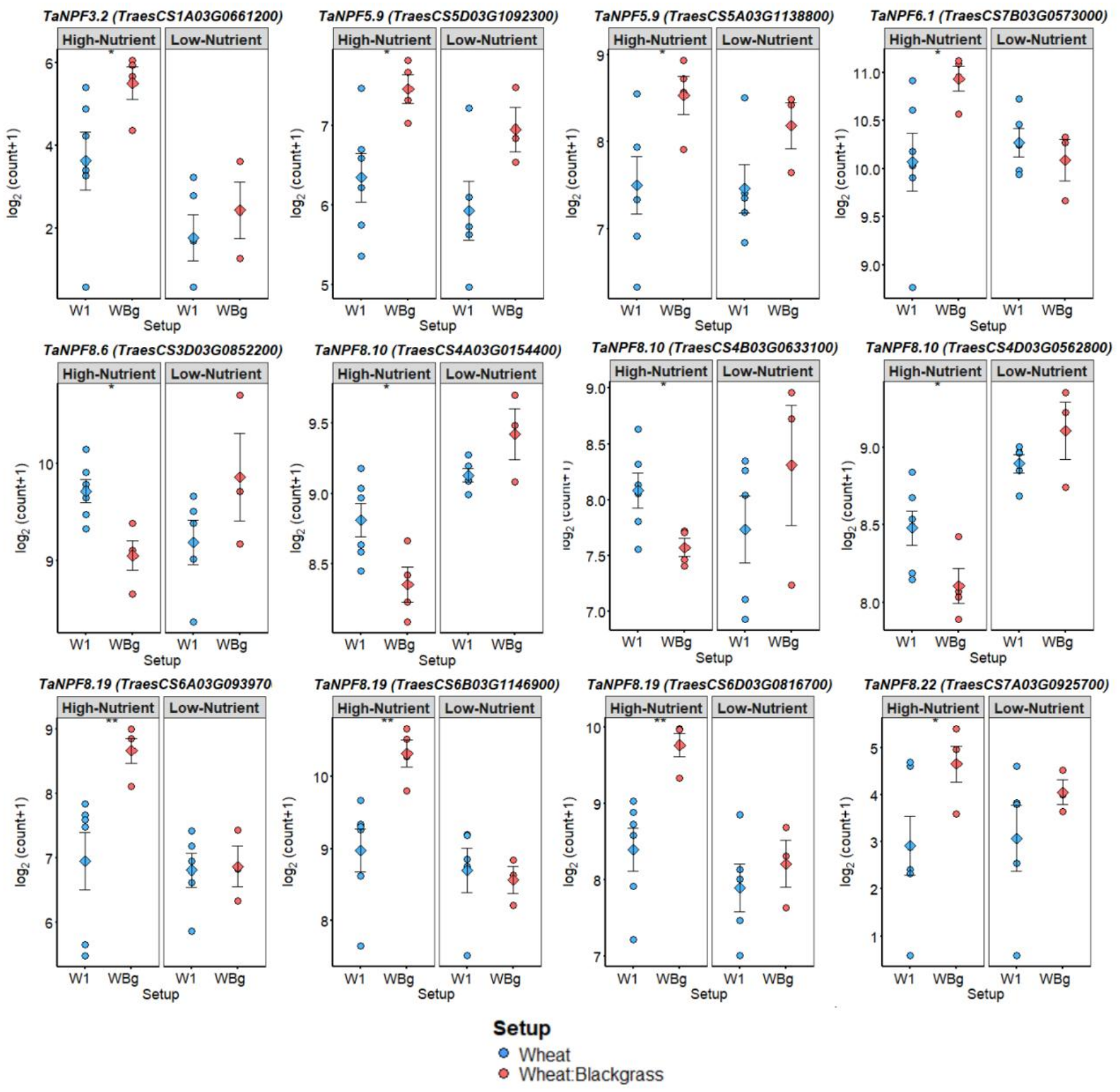
BLACKGRASS PRESENCE UNDER HIGH-NUTRIENT CONDITIONS AFFECTED THE DIFFERENTIAL EXPRESSION OF WHEAT NITRATE TRANSPORTER 1 FAMILY MEMBERS. NORMALISED COUNTS EXPRESSED AS LOG_2_(COUNT+1), WITH STUDENT’S T-TEST CALCULATED BETWEEN W1 (BLUE) AND WBG (RED) SAMPLES UNDER HIGH-NUTRIENT (HN) AND LOW-NUTRIENT (LN) CONDITIONS. NUMBER OF SAMPLES WAS 6 HN W1, 4 LN W1, 5 HN WBG, 3 LN WBG.

### Blackgrass presence did not deplete residual nitrate relative to wheat grown alone

Blackgrass presence induced differential expression of nitrate transporters in the LRs of wheat Hereward (*TaNPF*, 8 up-regulated and 4 down-regulated; Figure 6), exclusively under HN conditions. This transcriptional response suggested that blackgrass presence may alter the nitrate availability experienced by wheat LRs. It was therefore hypothesised that blackgrass would compete for nitrate, reducing residual nitrate in the growth medium to a greater extent than a wheat plant alone. To test this hypothesis, Hereward, S0678, and S0699 were grown in optimal N solution and under wheat alone or wheat-blackgrass conditions, with Hereward additionally grown in a wheat-wheat setup. After 14-days of co-cultivation, the residual nitrate (NO_3_^−^) concentration in the solution was measured. Overall, both variety and neighbouring plants exerted significant effects on the residual nitrate (Two-way ANOVA F_(2, 28)_ = 14.31, *p* < 0.001, and F_(2, 28)_ = 32.65, *p* < 0.001, respectively). However, the effect of their interaction was not significant (F_(2, 28)_ = 1.27, *p* = 0.3), indicating that the effect of the neighbour setup did not differ among varieties.

When wheat was grown alone, residual nitrate did not differ among varieties (Sidak HSD *p* > 0.05). Residual nitrate in the S0699-blackgrass setup was 7% lower than in the Hereward-blackgrass setup (*p* < 0.05), and 11% lower than in the S0678-blackgrass setup (*p* < 0.01; Figure 7), indicating a greater nitrate depletion by the S0699-blackgrass pairs. In Hereward, residual nitrate was highest in the wheat-blackgrass setup, intermediate in the wheat alone setup (10% lower than wheat-blackgrass, *p* < 0.01), and lowest in the wheat-wheat treatment (11% lower than wheat alone, *p* < 0.01; and 23% lower than wheat-blackgrass, *p* < 0.001; Figure 7). In S0678, residual nitrate in the wheat-blackgrass setup was 10% higher than in the wheat alone setup (*p* < 0.01), whereas in S0699, residual nitrate did not differ between the two setup (*p* > 0.05). These findings indicate that, across all varieties and contrary to the hypothesis, blackgrass presence did not reduce residual nitrate relative to wheat grown alone. Instead, blackgrass captured less nitrate relative to wheat, suggesting that the nitrate uptake capacity of wheat-blackgrass pairs was retained only in S0699.

**FIGURE 7.**
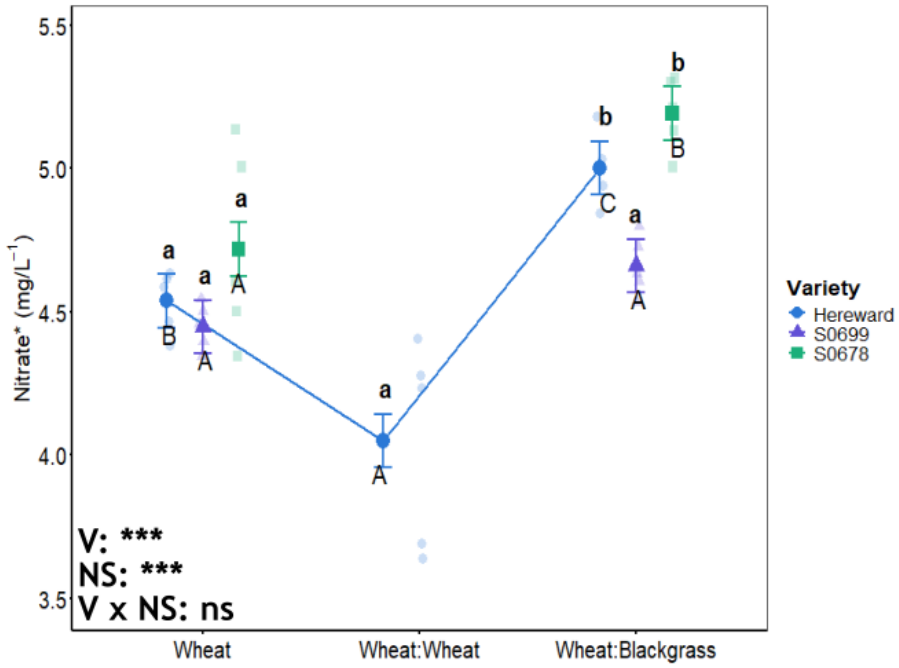
BLACKGRASS PRESENCE DID NOT DEPLETE RESIDUAL NITRATE RELATIVE TO WHEAT GROWN ALONE. NEIGHBOURING SETUPS WERE WHEAT ALONE, WHEAT:WHEAT, AND WHEAT:BLACKGRASS, WHILE VARIETIES WERE HEREWARD, S0678, AND S0699. DATA ARE SHOWN AS RAW POINTS (FIVE SAMPLES PER VARIETY PER SETUP, EXCEPT WHEAT:WHEAT HEREWARD), MEANS ARE ESTIMATED MARGINAL MEANS, AND ± STANDARD ERROR. ANALYSIS OF DEVIANCE RESULTS INCLUDE P-VALUES (0.001 = “ *** “, 0.01 = “ ** “, 0.05 = “ * “, 0.1 = “ . “, 1 = “ NS “ (NON-SIGNIFICANT)). LOWERCASE LETTERS SHOW COMPACT LETTER DISPLAYS (CLD) FROM SIDAK-ADJUSTED PAIRWISE COMPARISONS (Α = 0.05) OF VARIETIES WITHIN EACH SETUP; UPPERCASE LETTERS COMPARE SETUPS WITHIN EACH VARIETY. MEANS SHARING A LETTER DO NOT DIFFER SIGNIFICANTLY.

## Discussion

The presence of a neighbouring plant constitutes a significant challenge for a plant, particularly in the context of an agricultural field where it can lead to yield loss. Crop-weed competition remains poorly characterised and yet, understanding these may offer novel strategies for integrated weed management strategies. Here, root-to-root interactions between wheat and blackgrass were investigated at different scales, through field and under controlled conditions.

### The potential of biological blackgrass control

Our understanding of the effects of blackgrass on wheat has been growing over the years with studies reporting effects across multiple level such as plant architecture and physiology (Clark et al., 2025; Finch et al., 2017), biochemical (Bertholdsson, 2012; Hickman et al., 2025), field level (Kanomanyanga et al., 2026; Lutman et al., 2013; Wenda-Piesik et al., 2022), and now at the transcriptional level (Fig.3). Given the promising potential of biological blackgrass control as a sustainable alternative to herbicides (Andrew et al., 2015; Bertholdsson, 2010; Lutman et al., 2013), this study tested the hypothesis that there are wheat varietal differences in blackgrass biomass suppression under natural field conditions.

The tillage regime exerted a strong effect on blackgrass biomass, with deep non-inversion significantly reducing blackgrass biomass, particularly under HN conditions (Figure 1B). These findings corroborate with previous studies demonstrating that mechanical soil disturbance disrupts blackgrass emergence and growth (Moss, 1979, 1985b, 1985a, 2019). Given that more farmers are adopting regenerative agriculture practices including direct drilling (Eslami, 2025), and that many blackgrass populations are resistant to major herbicides (Moss, 2017), blackgrass control may become increasingly problematic (Moss, 2019). Wheat varietal differences in blackgrass suppression were identified exclusively under direct drill and optimal N conditions (Figure 1A), indicating that the suppressive capacity of wheat is genotype-dependent but conditionally expressed. Two features of this pattern merit further discussion. Firstly, the conditional nature of the effect suggests that varietal differences in suppression are not constitutive traits expressed under all field conditions but rather are revealed only when N is non-limiting and soil disturbance is minimal. Under deep non-inversion tillage, blackgrass biomass was uniformly low across all varieties and N rate conditions, indicating that the tillage regime itself constrained blackgrass growth to the point where additional varietal suppression was minimal. Conversely, at the low N rate, blackgrass growth may have been N-limited, again, leaving little scope for varietal differences to manifest. Therefore, genetic differences in suppression become relevant only when the weed is sufficiently vigorous for competition to be strong. Secondly, the pattern provided a rational basis for selecting contrasting varieties for the subsequent experiments, thus, the field trial served its intended purpose: it established that variation in suppression exists within the wheat germplasm, identified the conditions under which that variation exists, and supplied contrasting varieties required to investigate its underlying mechanism.

There are limitations to our findings since the trial was a single-season, single-site with three replicates, and the 14 commercial lines assessed included commercial and pre-breeding lines that may not represent the full range of genetic variability within the wheat germplasm. Therefore, additional field trials are required to ensure that results are reproducible and that wheat varietal suppression is consistent. At this point, it is unclear which specific traits enable these differences, but several hypotheses can be proposed. For instance, wheat varieties which were able to suppress blackgrass may have released allelochemicals that inhibit blackgrass growth (Bertholdsson, 2012). Alternatively, competitive root systems in those varieties may outcompete blackgrass, particularly under direct drill regimes where early root establishment is critical (Lutman et al., 2013). Lastly, microbial interactions in the rhizosphere, such as the recruitment of beneficial fungi or bacteria, could contribute to blackgrass suppression (Haichar et al., 2014). To further explore these mechanisms, identifying the specific wheat traits responsible for blackgrass suppression will be critical for developing weed-resilient wheat varieties.

### Wheat varietal differences in blackgrass tolerance

Under direct drill and optimal N conditions, the pre-breeding lines S0678 and S0699 exhibited contrasting blackgrass suppression in the field trial, with S0699 reducing blackgrass biomass by over 75% compared to S0678 (Figure 1A). Therefore, subsequent experiments included both lines to evaluate their root response to blackgrass competition. Two hypotheses were tested: (i) that root development differs more strongly among wheat varieties than among neighbouring setups, and (ii) that root responses to blackgrass are genotype-dependent, with S0678 and S0699 responding in contrasting ways.

Consistent with the first hypothesis, the three wheat varieties (Hereward, S0678, and S0699) differed significantly in total and lateral root length, average root diameter and root surface area, whereas neighbouring plants affected only total and seminal root length and seminal root number (Figure 2). This suggests that the genotype constitutes the dominant source of variation in root development at this stage. Additionally, varietal differences in root architecture traits may be dependent on the neighbouring setup, as demonstrated by its effect on seminal root length and number (Figure 2B and E).

These neighbour effects differed from those reported by Finch et al. (2017), and the discrepancies are informative about the role of the growth environment. Finch et al. (2017), using HN gel media, found that neighbouring wheat, but not blackgrass, reduced the seminal root length of Hereward, and that lateral root length was greater in plants grown alone than in those neighboured by wheat or blackgrass. In the present study, HN semi-hydroponic HN conditions, blackgrass did not affect seminal root length of Hereward but reduced its seminal root number, while lateral root length was unaffected by either neighbour in Hereward (Figure 2B, C, and E). The two studies are not directly comparable for any further traits, and the measurements also differed: Finch et al. (2017) quantified seminal root length and cumulative LR length using SmartRoot, whereas here, seminal root length was measured using SmartRoot, and LR length was quantified by subtracting seminal root length from total root length measured in RhizoVision Explorer, which is perhaps less specific. In addition, there were strong differences in the nutrient concentration between the gel medium reported in Finch et al. (2017) which consisted of full-strength MS medium containing 41.22 mM NH_4_NO_3_, and 37.58 mM KNO_3_, and the semi-hydroponic HN system used here contained 3 mM NH_4_NO_3_, and 4.5 mM KNO_3_.

The two pre-breeding lines, S0678 and S0699, exhibited contrasting root responses to neighbours. Neighbouring plants, whether wheat or blackgrass, reduced total, seminal, and lateral root length, as well as root surface area in S0699, whereas S0678 was unaffected by blackgrass and increased lateral root length under a wheat neighbour. Hereward, in contrast, was largely insensitive to neighbours, except blackgrass reducing seminal root number (Figure 2E). This suggests that at 10-days of age, S0678 is more blackgrass-tolerant at the root level than S0699, indicating strong genotypic differences in blackgrass tolerance. Notably, the pattern of root-level blackgrass tolerance was not concordant with the pattern of field suppression. In S0678 plots at stem elongation, blackgrass biomass was highest, while its root development was unaffected by blackgrass under controlled lab conditions at juvenile stage. Conversely, in S0699 plots at stem elongation, blackgrass biomass was lowest, while its root development was affected by blackgrass under controlled lab conditions at juvenile stage. This non concordant relationship is consistent with Clark et al. (2025), who reported that the ability to tolerate blackgrass is not necessarily correlated with its ability to suppress blackgrass.

### Nutrient availability exerted a stronger effect on the transcriptome of wheat LRs, compared to neighbouring blackgrass

Plants integrate signals from both nutrient availability and neighbouring plants to adapt their growth strategies (Armas & Pugnaire, 2011; Cahill et al., 2010; Mommer et al., 2012). Our data suggest that this is also the case for wheat plants growing under varied nutrient rates and in the presence of a neighbour. A possible mechanism of integration is for genes to be regulated by both the presence of a neighbour and the availability of nutrients in the growth medium. Previous studies demonstrated how wheat roots were longer under LN conditions than under HN conditions, with wheat LR length reduced in the presence of neighbouring plants, including blackgrass, exclusively under HN conditions (Finch et al., 2017). This suggests a nutrient-dependent modulation of root responses to competition. Therefore, it was hypothesised that the transcriptome of wheat LRs is more strongly modulated by nutrient availability than by blackgrass.

In Hereward, the nutrient availability exerted a stronger effect on the transcriptome of wheat LRs than the neighbouring blackgrass presence (Figure 3). This indicates that, at the 11-day seedling stage, wheat prioritises nutrient foraging strategies over competitive interactions. Wheat LRs exhibited transcriptomic responses to varying nutrient treatments, with the presence of neighbouring blackgrass further amplifying these responses, suggesting that weed competition intensifies wheat’s need to forage for nutrients (Horvath et al., 2019). Moreover, the direct effect of blackgrass accounted for three-fold more DEGs under HN conditions compared to LN conditions (Figure 3C), thereby indicating that blackgrass may exert a stronger competitive pressure under optimal nutrient availability. This could be due to blackgrass thriving and exhibiting an aggressive growth in HN soils, thereby increasing its competitive advantage (Moss, 2017; Varah et al., 2020). Alternatively, wheat may down-regulate nutrient foraging genes under HN conditions, making it more vulnerable to blackgrass root competition. These findings highlight the dominant role of nutrient availability in shaping the transcriptomic responses of wheat LRs to neighbouring blackgrass. Moreover, these results raise questions about stage-specific priorities in wheat and the interplay between nutrient availability and weed competition, which could have implications for developing weed-resilient wheat varieties. It is not clear whether blackgrass releases more allelochemicals under HN conditions, which coupled with its aggressive growth, may also increase its competitive advantage over wheat.

### Wheat lateral roots may detect blackgrass through changes in the nitrate availability of the growth media

Previous studies identified *SnRK1* as a weed-interference gene in *Arabidopsis* and grasses such as maize (Horvath et al., 2023). Here, it was hypothesised that wheat *SnRK1* would likewise respond to blackgrass presence, and, consistent with this hypothesis, *TaSnRK1.2* was down-regulated in the presence of blackgrass exclusively under HN conditions (Figure 5), alongside a further 57 genes involved in response to external and biotic stimuli (Supplementary Table 1). However, the mechanism of blackgrass perception in wheat remained poorly understood. One hypothesised mechanism was underground competition, i.e., blackgrass would reduce nitrate availability in the growth media, consequently altering the expression of wheat nitrate transporters. Consistent with the transcriptional component of this hypothesis, 8 wheat nitrate transporter genes were up-regulated and 4 were down-regulated exclusively in the presence of blackgrass under HN conditions (Figure 6). Contrary to the competition component, however, residual nitrate in the wheat-blackgrass setup was significantly higher than in the wheat-wheat or wheat alone setup (Figure 7). Taken together, these results dissociate transporter regulation from external nitrate availability, as wheat exhibited a nitrate transport transcriptional response despite higher nitrate remaining in the growth media. This pattern suggests that blackgrass does not deplete nitrate available to wheat but instead interferes with nitrate uptake or nitrate sensing directly. For instance, blackgrass root exudates or signals inhibit nitrate uptake in wheat LRs, prompting a compensatory transcriptional response. Future work should test whether blackgrass exudates inhibit nitrate uptake in wheat by applying blackgrass root exudates to wheat in the absence of the weed.

## Conclusions

Root-to-root interactions between wheat and blackgrass are shaped by nutrient availability, genotype, and the agricultural environment. In the field, wheat varietal differences in blackgrass suppression emerged only under direct drilling and optimal N conditions. Root-level tolerance and field suppression were not concordant: S0678 tolerated blackgrass belowground yet blackgrass biomass was highest in S0678 plots, while the reverse held for S0699. At the transcriptomic level, nutrient availability shaped the wheat lateral root transcriptome more strongly than blackgrass presence. Nevertheless, blackgrass induced a distinct response under optimal N, including nitrate transporter regulation, the weed-interference gene *TaSnRK1.2*, along with 57 putative weed-interference genes. Blackgrass presence did not reduce residual nitrate, reflecting direct interference with nitrate uptake or sensing in wheat lateral roots, rather than competition through depletion. Overall, varietal blackgrass suppression is feasible but contingent on field conditions, and its mechanism involves perception and interference belowground, rather than simple resource competition. Identifying the underlying traits and signals is a priority for breeding weed-resilient wheat and reducing herbicide reliance.

## Materials and methods

### Field trial site and experimental design

The field trial took place during the 2024-2025 growing season, and was located at Childerley, Cambridge, England, UK (52.24984 N, -0.03282 W). The soil was categorised as lime-rich loamy and clayey soil with impeded drainage, a pH of 6.42 ± 0.06, and a bulk density of 1.18 ± 0.02. The field had been split in two halves, with the Northern side managed through deep non-inversion cultivation, while the Southern side subjected to a direct drill regime for 10 years.

The field design followed a randomised block design in which 14 commercial and pre-breeding wheat lines (Crusoe, Claire, Robigus, Skyfall, Siskin, Extase, Zyatt, S0676, S0677, S0678, S0699, S0722, S0731, S0741) were cultivated under a factorial design (tillage, Nitrogen treatment, set) in three plots each, for a total of 164 field plots (Figure 8A). The tillage regime was either deep non-inversion or direct drill, while the N rate was either low (50 Kg.ha^−1^ N) or optimal (220 Kg.ha^−1^ N). Each plot was 2 m wide and 12 m long, with 0.5m gap between plots.

**FIGURE 8.**
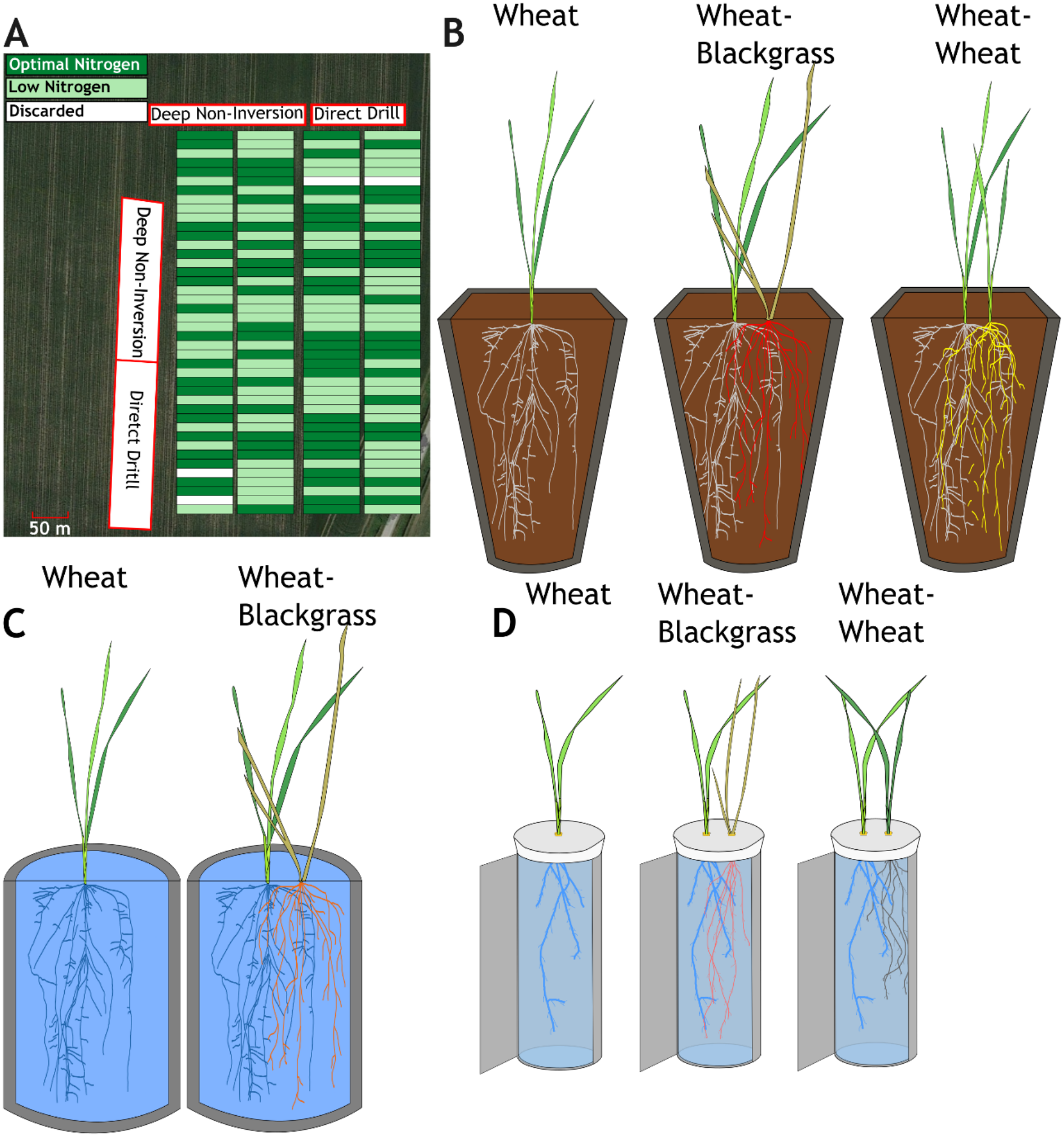
EXPERIMENTAL DESIGNS. A – ASSESSING BLACKGRASS BIOMASS SUPPRESSION USING A RANDOMISED BLOCK DESIGN OF 2 TILLAGE TYPES (DEEP NON-INVERSION, DIRECT DRILL), 2 NITROGEN RATES (LOW, OPTIMAL) AND 14 WHEAT VARIETIES; B – ASSESSING ROOT RESPONSES OF WHEAT (HEREWARD, S0678, AND S0699 VARIETIES) TO NEIGHBOURING PLANTS (WHEAT OR BLACKGRASS); C – INVESTIGATING TRANSCRIPTOMIC RESPONSES OF WHEAT (HEREWARD VARIETY) LATERAL ROOTS TO BLACKGRASS; AND D - DETERMINING RESIDUAL NITRATE RESPONSES IN WHEAT (HEREWARD, S0678, AND S0699 VARIETIES) TO NEIGHBOURING PLANTS (WHEAT OR BLACKGRASS).

### Field trial sample collection

Blackgrass infestation was present throughout the field and in the experimental trial. Blackgrass plants were collected between 14^th^ -16^th^ May 2025 when blackgrass reached the flowering stage, before seed shed (Zadoks scale 29, 69), while wheat plants were at the stem elongation stage (Zadoks scale 23, 31)(Zadoks et al., 1974). All blackgrass plants were counted per plot, then placed in marked paper bags. Blackgrass density m^−2^ was calculated as

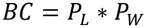

where BC = blackgrass counts per plot, PL = plot length (in m), and PW = plot width (in m). Subsequently, samples were dried in an oven for 48 hours at 90°C. Tillers were counted for each plant, summed per plot, then belowground organs were discarded due to destructive uprooting, and only blackgrass aboveground dry biomass was weighed.

### Plant material

Facultative winter wheat seeds of Hereward variety, synthetic hexaploid wheat derivative lines S0678 and S0699, and blackgrass seeds (heterogenous, harvested in July 2023) were obtained from Niab, (Histon, UK).

For the RNA-sequencing (RNA-seq) experiment, Hereward seeds were obtained from Hutchingson Ltd (UK), while blackgrass seeds were obtained from the Broadbalk experiment (gift from Dr. S. Moss, Rothamsted Research, UK).

### Plant germination

Blackgrass seeds were manually de-husked by removing the palea and lemma using a scalpel prior to seed sterilisation. Wheat and blackgrass seeds were surface sterilised according to the following procedure: the seeds were washed with 70% (v/v) ethanol for 5-minutes, briefly rinsed with sterile distilled water, incubated with 5% (v/v) sodium hypochlorite for 5-minutes, and then rinsed 5-times with sterile distilled water. All seeds were transferred to Petri dish (120 mm length, 120 mm width, 10 mm height) containing filter-paper imbibed in water and incubated at 25°C for 48-hours (72-hours for the residual nitrate experiment).

### Seed stratification

Seed stratification was performed only for the residual nitrate experiment. N12 Hoagland (N12H; Supplementary Figure 2) modified solution and Murashige-Skoog (MS) 1.5% (w/v) phytagel (Sigma-Aldrich, USA), providing sufficient nutrient availability, were prepared according to previously described methods (Finch et al., 2017; Taulemesse et al., 2015). The bottom part of 200 μL yellow tips was cut using a pair of scissors, then placed upside down on paper tape followed by adding 0.3 mL of MS phytagel onto each tip and left to solidify for 30-minutes. Subsequently, 30mL of N12H solution was added to each 30 mL tube (90 mm height, 25 mm diameter), then wrapped with tin foil. Afterwards, tube lid seals were puncture and taped to the tubes with micropore, then the yellow tips were placed through the punctured seals, and sterilised seeds were placed through the yellow tips. Tubes were marked, placed onto racks, then transferred to Conviron Adaptis A1000 growth chambers, where growth conditions were set to 16-hours light day/night, 22/18°C temperature day/night, and artificial white light intensity of PAR 575 μmol m^−2^ s^−1^.

### Experimental setups

To establish competitive conditions, blackgrass seeds were sterilised on day 1 and transferred to growth chambers on day 3. Wheat seeds were sterilised on day 11 and transferred to growth chambers on day 14. The seeds of focal wheat (Plant Of Interest, POI) and neighbouring plants (wheat or blackgrass) were spaced one cm apart. This approach was taken across all experiments. For the root phenotyping experiment, plants were grown under HN semi-hydroponic (1:1 terragreen:sand (v/v)) conditions, under three neighbouring setups: wheat alone (W), wheat-wheat (WW), and wheat-blackgrass (WB; Figure 8B). For the RNA-seq experiment, plants were grown under HN and LN artificial gel media, either wheat alone (W1) or wheat neighboured by blackgrass (WBg; Figure 8C). For the residual nitrate experiment, plants were grown in N12H solution, under three neighbouring setups: wheat alone (W), wheat-wheat (WW), and wheat-blackgrass (WB; Figure 8D).

### Plant growth conditions

#### Growth conditions for the root phenotyping experiment

Plants were grown in individual containers cut from tree trays (Modiform BV, the Netherlands) and filled with terragreen (Melcourt Industries Ltd) mixed with sand (Oil Dri All Purpose®) in 1:1 proportions (v/v), followed by pouring 62.5 mL deionised water per container, and placing 4 containers onto small trays (150 mm length, 150 mm width, 10 mm height). Each set of 4 containers represented one neighbouring setup; thus, they were placed on separate small trays, one for each neighbouring setup. These small trays were transferred to Conviron Adaptis A1000 growth chambers, where growth conditions were set to 16-hours light day/night, 22/18°C temperature day/night, and artificial white light intensity of PAR 110 μmol m^−2^ s^−1^. All containers were watered using a modified N12H solution adapted from previously described protocol (Taulemesse et al., 2015), by pouring 200 mL of solution onto each individual small tray every 2-3 days.

#### Growth conditions for the RNA-seq experiment

Plants were grown as described previously in Finch et al. (2017). Briefly, plants were placed in growth chambers under the following conditions: 16-hours light day/night, 25°C constant temperature, light intensity of Photosynthetically Active Radiation (PAR) 78 μmol m^−2^ s^−1^.

#### Growth conditions for the residual nitrate experiment

Plants were grown in tubes placed onto racks, then transferred to Conviron Adaptis A1000 growth chambers, where growth conditions were set to 16-hours light day/night, 22/18°C temperature day/night, and artificial white light intensity of PAR 575 μmol m^−2^ s^−1^. All tubes had their N12H solution refreshed every 2-3 days.

#### Sampling plants for the root phenotyping experiment

After co-cultivating wheat and blackgrass for 10-days, all containers were photographed on a black background using a digital camera (MGC v9.3.160) using default options (F-stop f/1.6, focal length 6 mm, exposure time 1/25 seconds, ISO speed ISO-581, exposure bias 0 step, no flash), resulting in JPG images of 4080 x 3060 (width x height) pixels, 96 DPI, and sRGB colour representation at 24-bit depth.

Wheat POI plants were carefully removed from containers, gently root washed and placed on a clear Perspex tray filled with a layer of water, then scanned by employing the V800 Epson Perfection scanner and the <u>WinRHIZO™ v2016a software</u> at 300 PDI using default settings, resulting in TIF images 2550 x 3509 pixels (width x height) at 24 bit depth. Then, samples were placed in an oven at 80°C for 48-hours, dried until constant weight, then dry weight was measured.

### Root phenotyping image analysis

Root segmentation was conducted using the Labkit plugin v0.4.0 (Arzt et al., 2022) within ImageJ v1.54p (Schindelin et al., 2012). A wheat root segmentation classifier was generated and trained by labelling only wheat roots as foreground and tray as background using default Pixel classification settings. An ImageJ script was used to batch-segment all wheat roots once an accurate classifier was created. The resulting segmented wheat root images were saved as black roots on white background in PNG format, suitable for root quantification via RhizoVision Explorer v2.0.3 (Seethepalli et al., 2021).

To quantify total root length, root depth, maximum root width, average root diameter, and root surface area, images were batch analysed using RhizoVision Explorer, with default parameters except the following: analysis mode – whole roots; DPI -300; keep largest component – false; root pruning threshold – 8. To quantify seminal root length, the SmartRoot plugin v4.21 (Lobet et al., 2011) within the FIJI software v1.54f was used, setting image resolution at 300 DPI. Lateral root length was calculated by subtracting seminal root length from total root length.

### Sampling RNA-seq plants

After co-cultivating wheat and blackgrass for 11-days, wheat LRs were gently pulled out of the gel media and directly plunged in RNAlater (recipe adjusted based on (Malmstrom, 2015)) to stop transcriptional responses. Wheat LRs were dissected and frozen in liquid N_2_, then RNA was extracted using the RNeasy Plant Mini Kit (Qiagen, Germany) following manufacturer’s protocol and including a DNAse treatment. The concentration of extracted RNA was checked using a NanoDrop™ 8000 spectrophotometer (Thermo Fisher Scientific, USA), and all samples showing good quality with A260/A280 ratio and A260/A230 ratio above 2. RNA quality was also verified at Novogene (UK) using bioanalyzer: 14 samples showed a pass, while 4 were held because of low amount of RNA, of which 3 indicated sufficiently high RIN values (8.6, 8.5, and 9.4), and only 1 indicated low RIN value (6.5; sample B3). RNA sequencing was performed by Novogene.

### RNA-seq pipeline

#### RNA-seq mapping and quantification

Raw RNA-seq data was received in fastq format. The RNA-seq pipeline (from raw data to featureCounts data) was executed on University College Dublin Sonic High Performance Computing cluster servers. Raw data quality was assessed using *FastQC* version (v) 0.12.1, contamination was assessed using *FastQ Screen* v0.15.2, while duplication rates and RNA metrics were assessed using *MarkDuplicates* and *CollectRNAseqMetrics* tools from *picard* v3.3.0. Subsequently, raw reads were mapped to *T. aestivum* L. reference genome IWGSC RefSeq v2.1 using *HISAT2* v2.2.1. Mapped reads were assigned to exons using *featureCounts* v2.0.1. The rest of the RNA-seq pipeline was executed on a local Windows 11 64-bit machine using R v4.5.

#### RNA-seq analysis

The number of reads varied per samples from 38 Mbp (Million base-pairs) for sample HN_W1_1 (high-nutrient wheat alone) to 80Mbp for HN_WBg_1 (high-nutrient wheat-blackgrass; Supplementary Figure 3). All samples exhibited a mean quality score above 34.8, adapter content below 1.6%, and per sequence GC content 50-55%, with double peaks at 47% and 67%. Minimal contamination was measured, with more than 98.4% of reads per sample not mapping to other genomes such as *Arabidopsis,* while bacterial contamination was negligible at 0.07% of reads mapping to *E. coli*, and no reads were mapped to control genomes. Subsequently, raw reads were mapped to the *T. aestivum* cv. Chinese Spring reference genome IWGSC RefSeq v2.1. On average, over 91.66% of reads were aligned to the reference genome, the alignment rate ranging from 90.41% to 92.9%. Mapped reads were assigned to exons, counting the number of reads to annotated genes. On average, 76% of the reads were assigned to genes, equivalent to 73 million reads per sample. Additionally, mapped reads were assigned to exons, resulting in a 74% alignment rate, equivalent to 67 million reads per sample. The featureCounts dataset contained 106,914 unique genes and was subjected to a filtering step to exclude low-expression genes, resulting in 76,319 genes. The filtered featureCounts dataset was further used for differential expression (DE) and functional annotation analysis.

#### Differential Expression Analysis

Low count genes were pre-filtered out, only genes that had a count sum above or equal to 18 (equal to sample number) were kept. Differential expression (DE) analysis was performed on featureCounts data using *DESeq2* v1.4.6 package (alpha=0.05), fitting an interaction model between nutrient treatment and neighbouring setup (design= ∼ treatment × setup). Differentially Expressed Genes (DEGs) were retrieved for each comparison using p_adj_ values < 0.05 and |log2FC| > 1. To visualise RNA-seq results, R packages *ggplot2* v3.5.1, *ggvenn* v0.1.10, *ComplexHeatmap* v2.22.0, and *circlize* v0.4.16 were employed.

#### Functional annotation of DEGs

To functionally annotate DEGs, gene ontology (GO) analysis was performed separately for up-regulated and down-regulated genes using *gprofiler2* v0.2.3 package. More specifically, the gost function with the following arguments was employed: query - DEGs, target organism - tarefseqv2, correction method - fdr, domain scope - annotated genes, significant genes - true, and sources GO:BP, GO:CC, and GO:MF (Biological Process, Cellular Component, and Molecular Function, respectively). Subsequently, all GO terms were submitted to REVIGO v1.8.1 webpage (Supek et al., 2011) to remove redundant GO terms using default settings, except for resulting list set to small (0.5) and selecting *T. aestivum (4565)* as species. To visualise the functional annotation of DEGs, R packages *gprofiler2* v0.2.3, *ggplot2* v3.5.1 and *enrichplot* v1.26.6 were used. Dotplots were created using *ggplot2* v3.5.1, and strip charts were created using plotCounts function of *DESeq2* v1.4.6.

### Measuring residual nitrate content

Residual nitrate (NO_3_^−^) content in the N12H solution was measured after 14-days of co-cultivation (2-days after refreshing the solution) using the QUANTOFIX Relax reflectometer (Macherey-Nagel, Germany) and QUANTOFIX semi-quantitative test strips. Nitrate content was higher than the maximum range detectable (< 500 mg/L) in some samples, and therefore, the N12H solutions were diluted 1:4 (v:v).

### Statistical data analysis

All statistical analyses were conducted in R v4.5 (Team, 2010) and R Studio v2025.05.0+496 (<u>Posit Team</u>). The root phenotyping experiment was conducted in two repetitions, with plants in the second repetition growing larger, despite unchanged growing conditions (Supplementary Figure 5). Therefore, a linear mixed-effects model was fit to accommodate the repetition (trait ∼ Variety * Setup + (1|Rep)), which was included as random intercept, and its variance component was significant for most traits (likelihood ratio test, *p* < 0.05; Supplementary Figure 4). After accounting for repetition, residual variation no longer differed significantly between repetitions (Student-s t-test, *p* > 0.05 for all traits; Supplementary Figure 4), indicating that batch effect was effectively minimised. All subsequent comparisons were based on estimated marginal means derived from this model, which are adjusted for the repetition effect in the root phenotyping experiment.

Linear mixed-effects models were fitted with lmer (*lme4* v1.1-37; α = 0.05) and tested with Type II Wald χ² tests (Satterthwaite degrees of freedom) to determine (i) the effect of tillage, Nitrogen rate, wheat variety, and their interactions on blackgrass biomass (formula: biomass ∼ Tillage * Nitrogen * Variety + (1|Rep) + (1|Rep:Set)); and (ii) the effect of variety, neighbouring setup, and their interactions on wheat RSA (formula: RSA ∼ Variety * Setup + (1|Rep)). Subsequently, pairwise comparisons of estimated marginal means used Sidak-adjusted p-values at α = 0.05, displayed as compact letter displays. Pairwise Two-Samples unpaired test was used to compare predicted marginal means in the field trial, while the measured traits (blackgrass biomass, tiller number, and density) were subjected to Pearson correlation. Student’s t-test was used to compare normalised counts in the RNA-seq experiment. Two-way ANOVA with Sidak HSD were used for the residual nitrate experiment. Plots were created using *ggplot2* v3.5.2 and *ComplexHeatmap* v2.24.1.

---

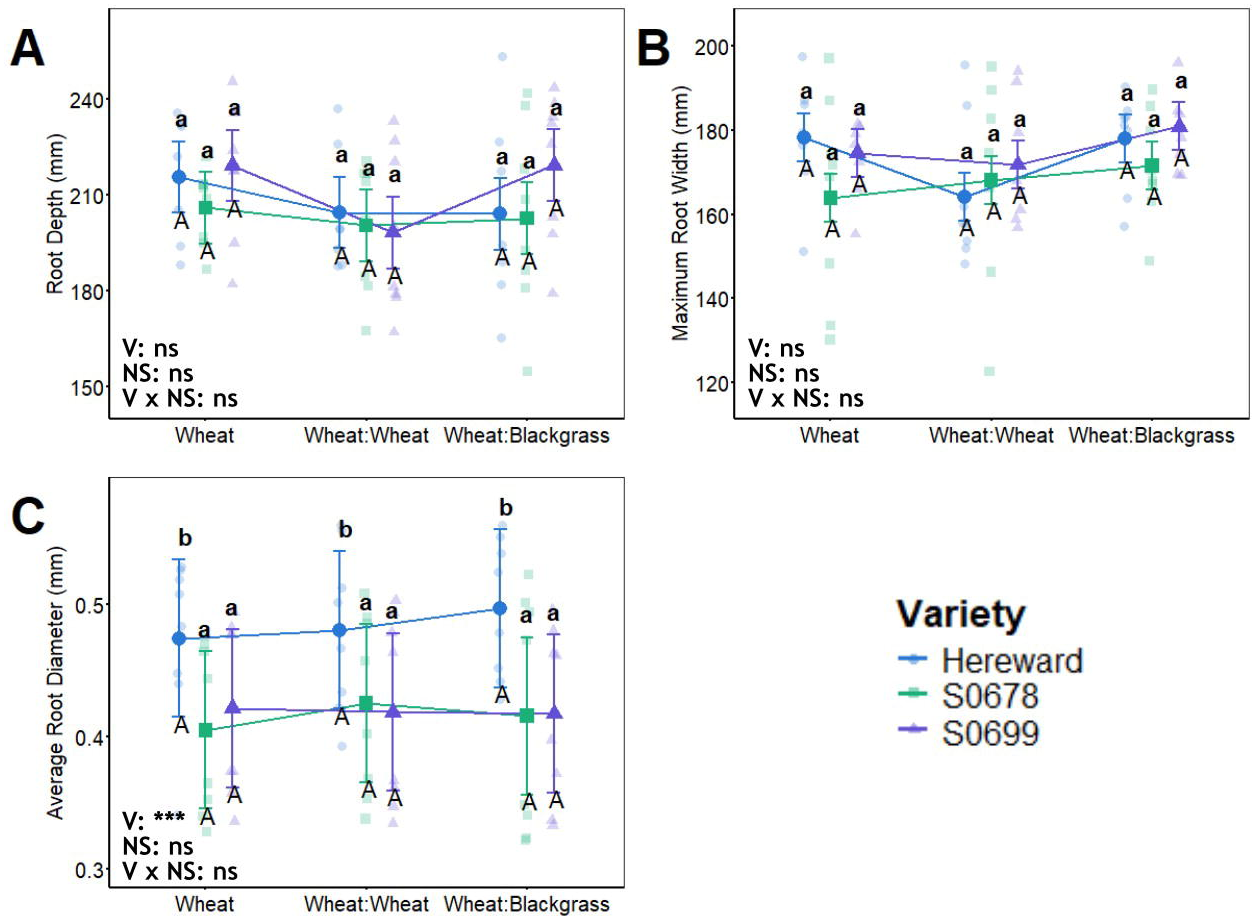

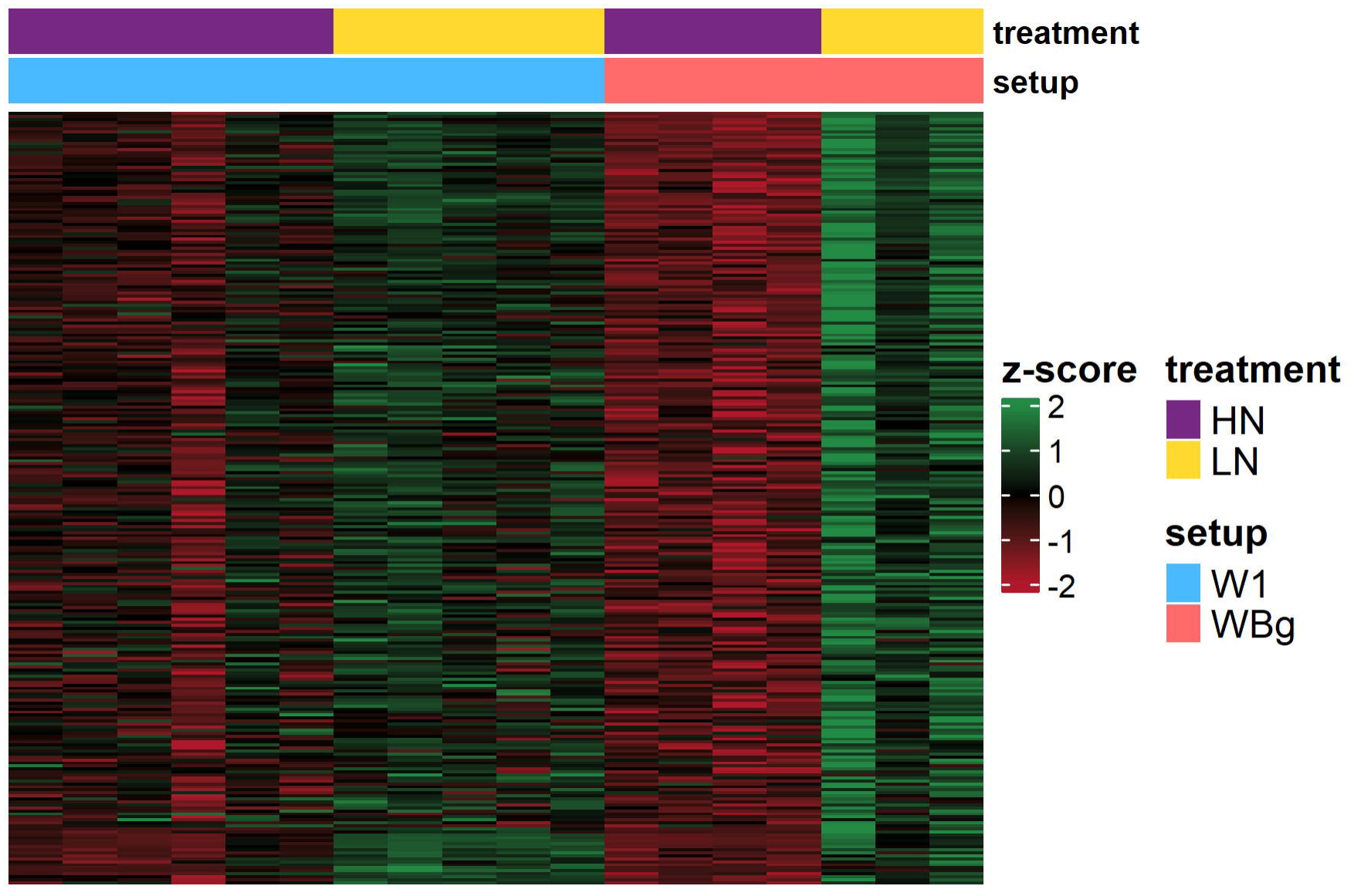

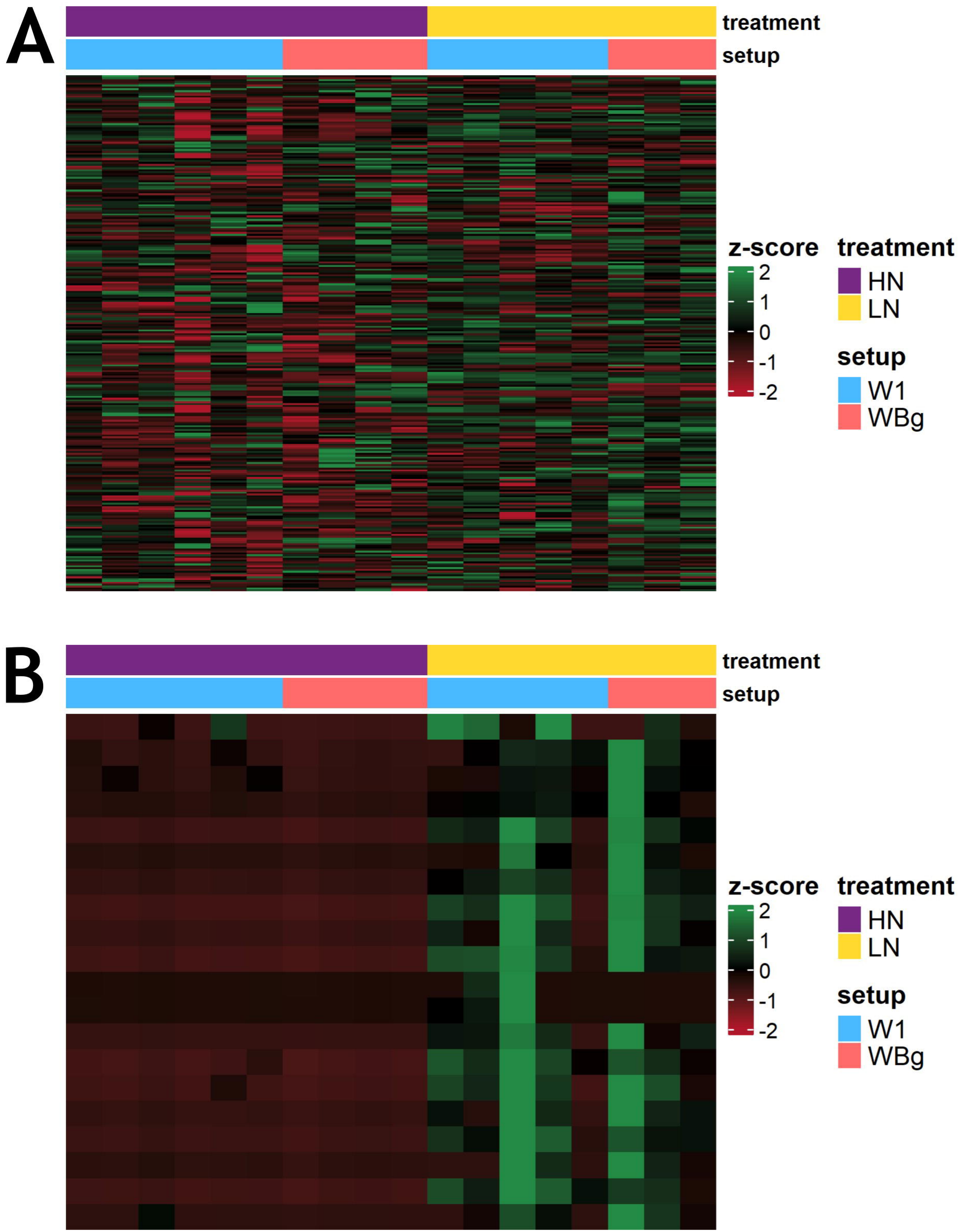

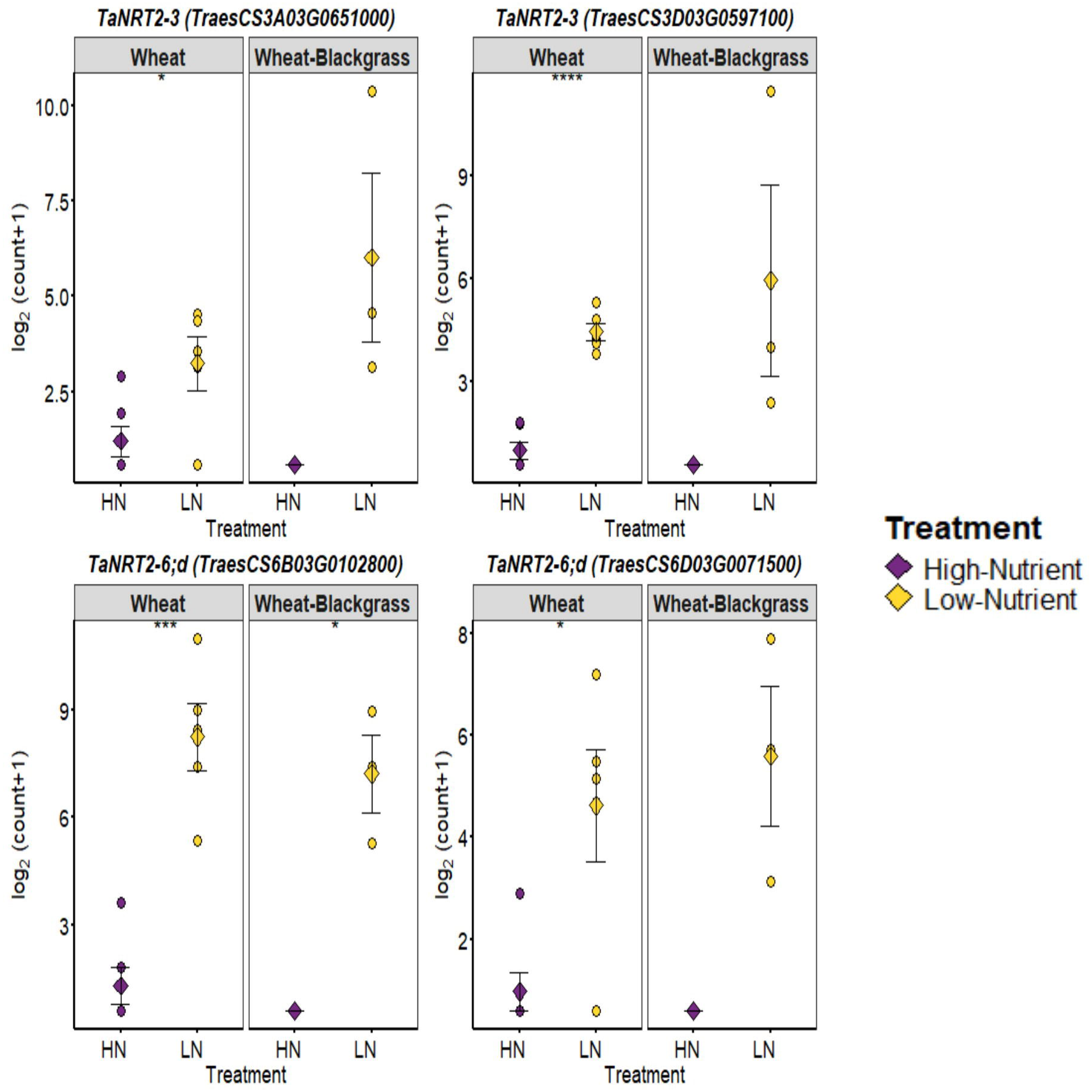

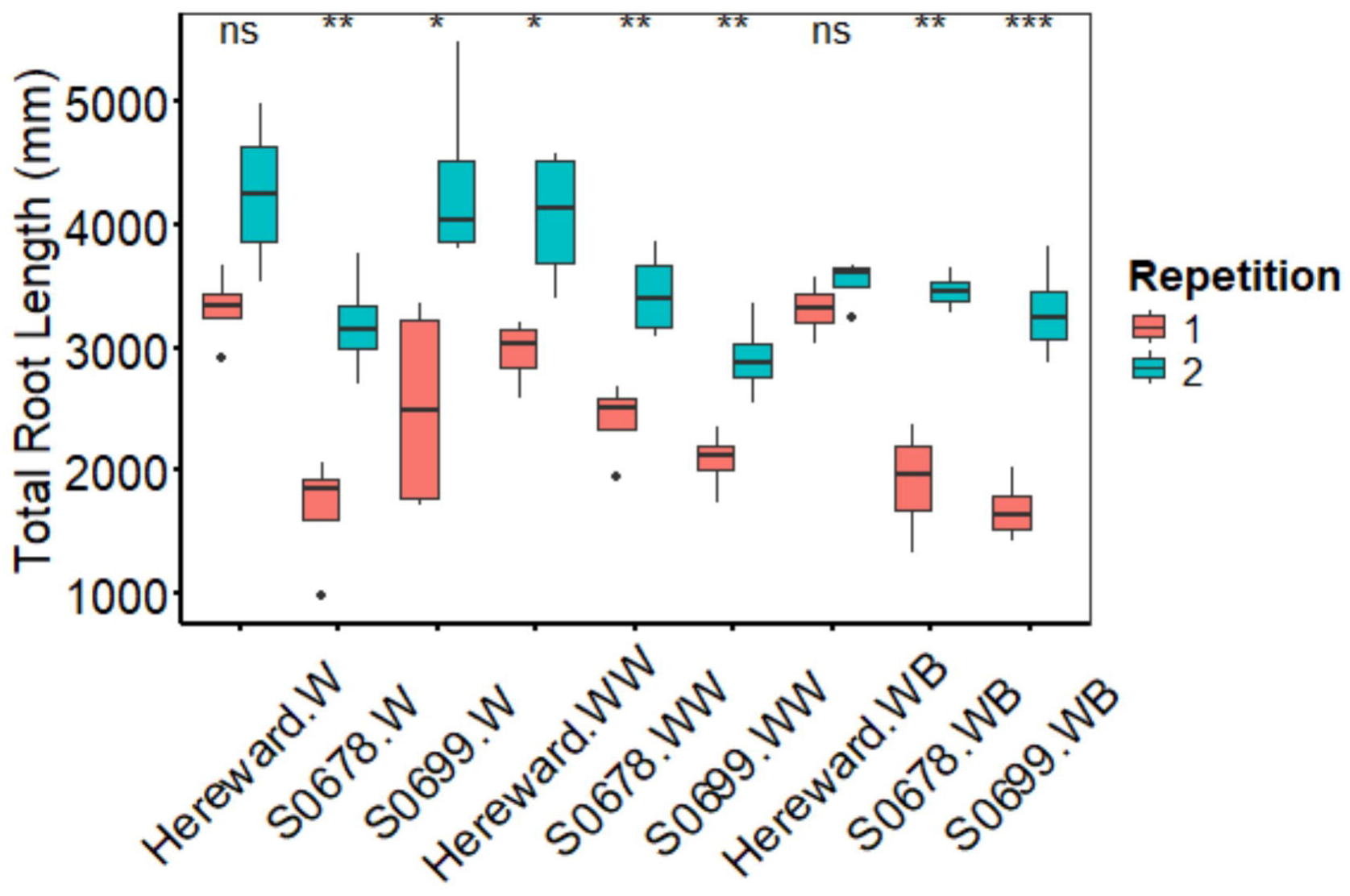

