## Supplementary Figures and Tables for "Investigating mechanisms of Wheat (*Triticum aestivum* L.) root perception of neighbouring Blackgrass (*Alopecurus myosuroides* Huds.) plants"

**Supplementary Data**

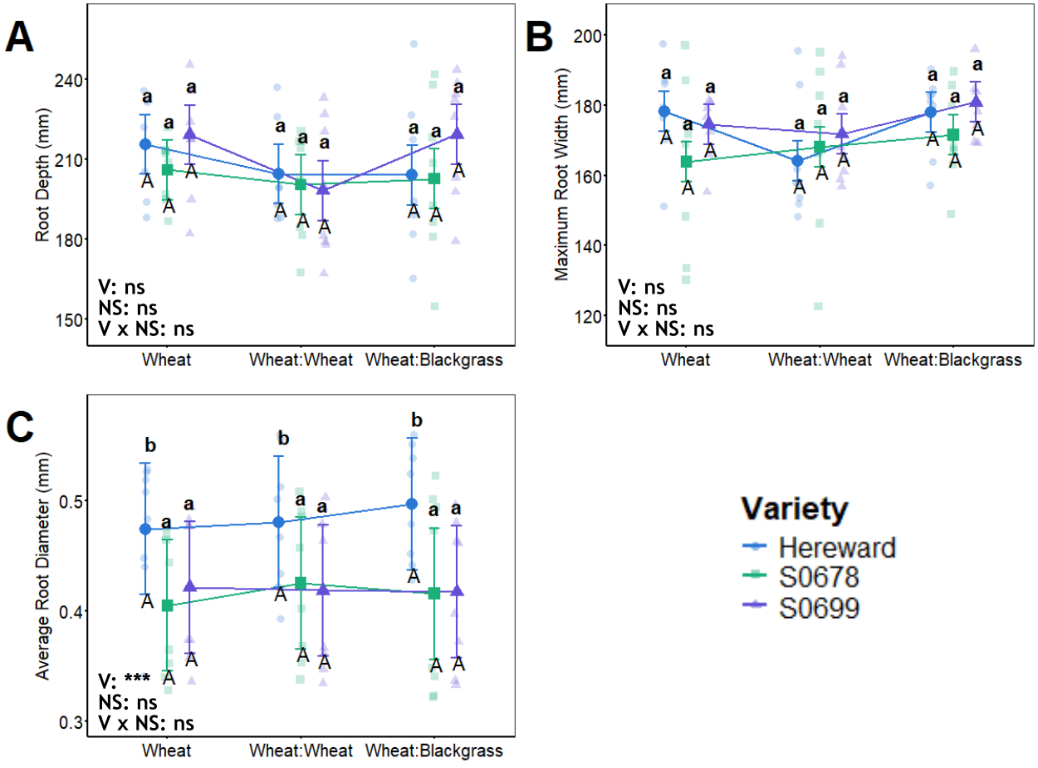

Supplementary Figure 1. Hereward exhibits a larger root diameter than S0678 and S0699. Neighbouring setups were wheat alone, wheat:wheat, and wheat:blackgrass, while varieties were Hereward, S0678, and S0699. Data are shown as raw points (eight samples per variety per setup across two experimental repetitions), means are estimated marginal means, and ± standard error. Analysis of deviance results include p-values (0.001 = ” *** ”, 0.01 = ” ** ”, 0.05 = “ * “, 0.1 = “ . “, 1 = “ ns “ (non-significant)). LOWERCASE letters show compact letter displays (CLD) from Sidak-adjusted pairwise comparisons (α = 0.05) of varieties within each setup; UPPERCASE letters compare setups within each variety. Means sharing a letter do not differ significantly. A – Root depth; B – Maximum root width; C – Average root diameter.

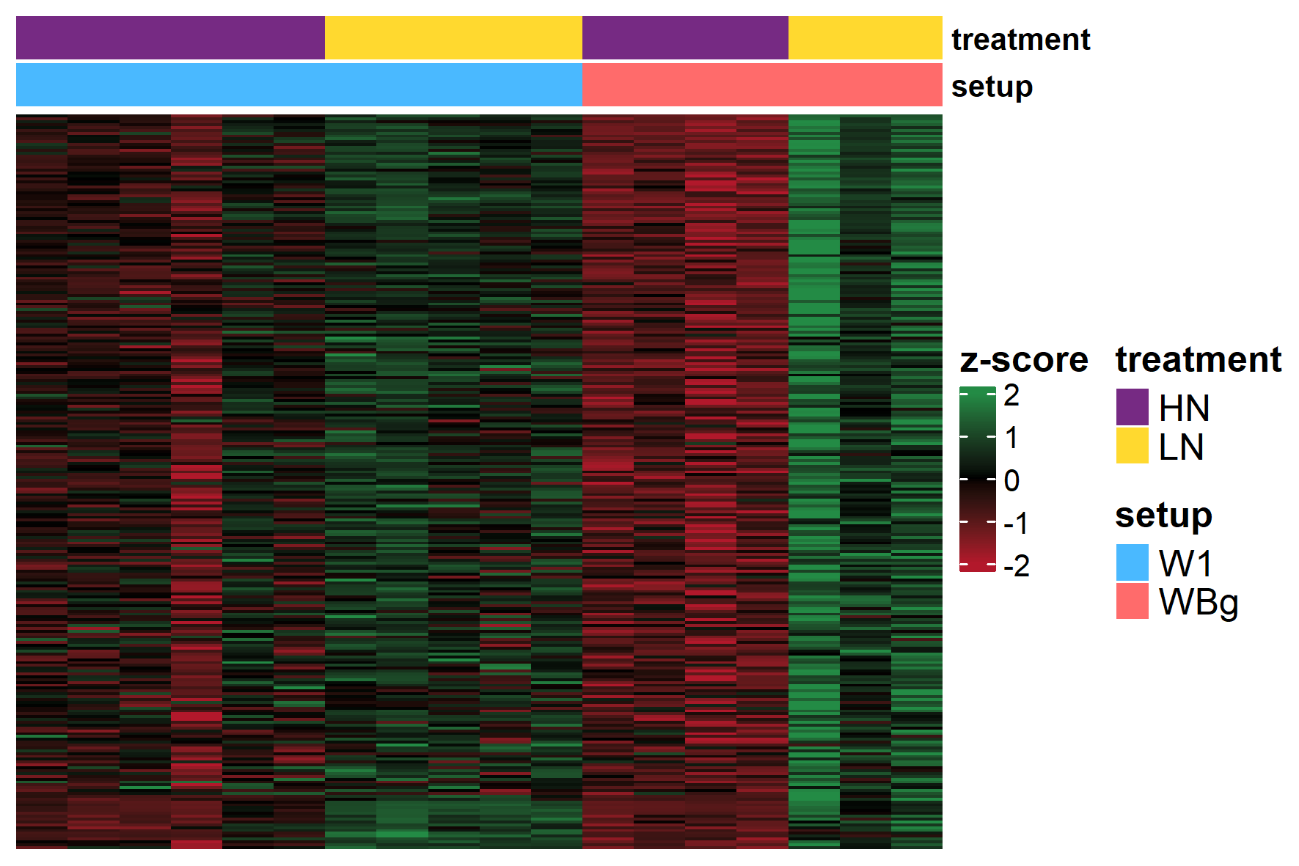

Supplementary Figure 2. Transcription levels of genes from Group 1. Each row represents a different gene homeolog, while columns represent different samples grouped by nutrient treatment (high-nutrient HN in purple, low-nutrient LN in yellow) and neighbouring setups (wheat alone W1 in blue, wheat-blackgrass WBg in red). Data are Z-scores of regularised log normalised counts (rlog) as generated by DESeq2.

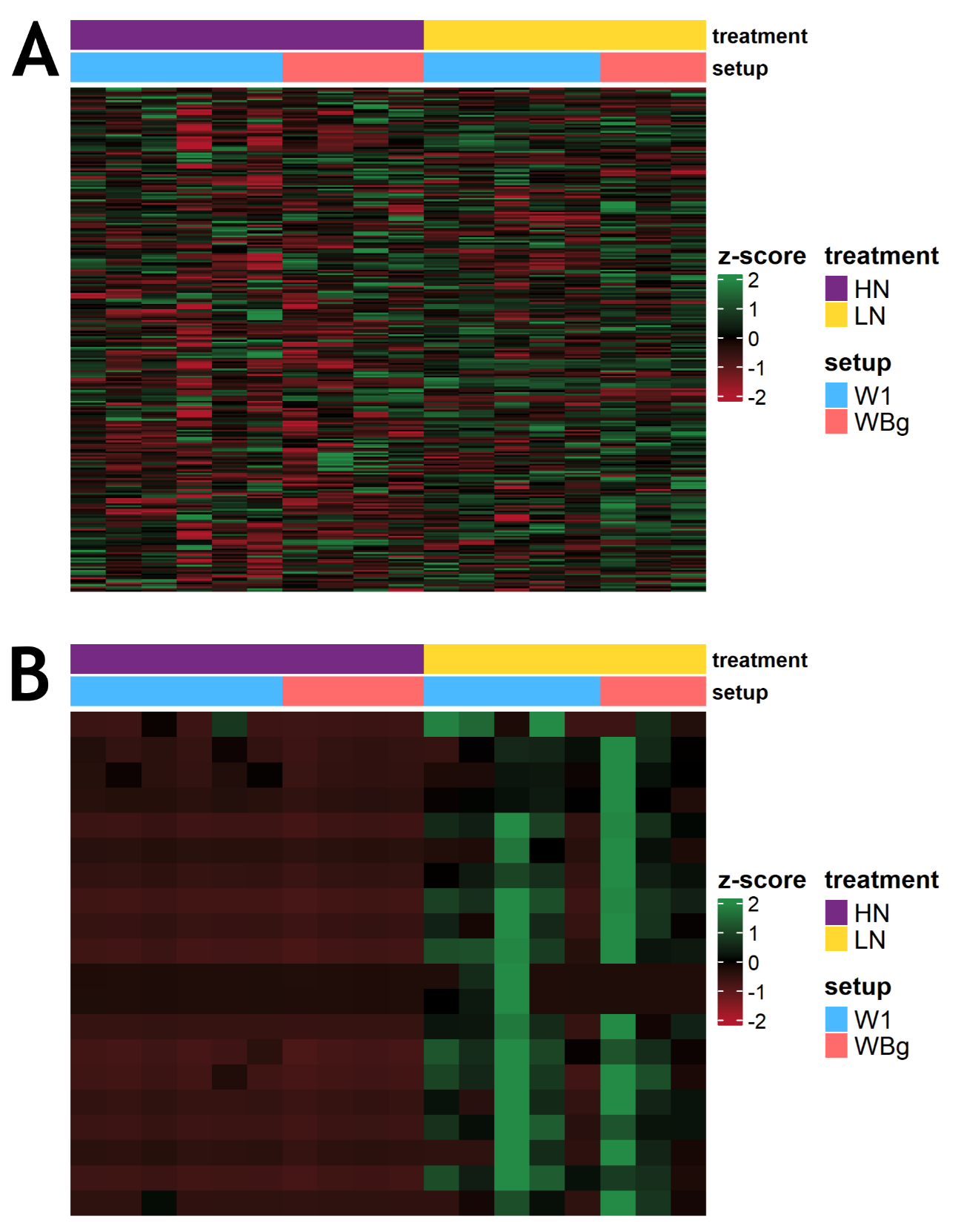

Supplementary Figure 3. Transcription levels of WHEAT NITRATE TRANSPORTER GENES. Each row represents a distinct gene homeolog, while columns represent different samples grouped by nutrient treatment (high-nutrient HN in purple, low-nutrient LN in yellow) and neighbouring setups (wheat alone W1 in blue, wheat-blackgrass WBg in red). Data are Z-scores of regularised log normalised counts (rlog) as generated by DESeq2. Green colour corresponds to higher transcripts, while red colour corresponds to lower transcripts. A – TANPF (NRT1); B – NRT2.

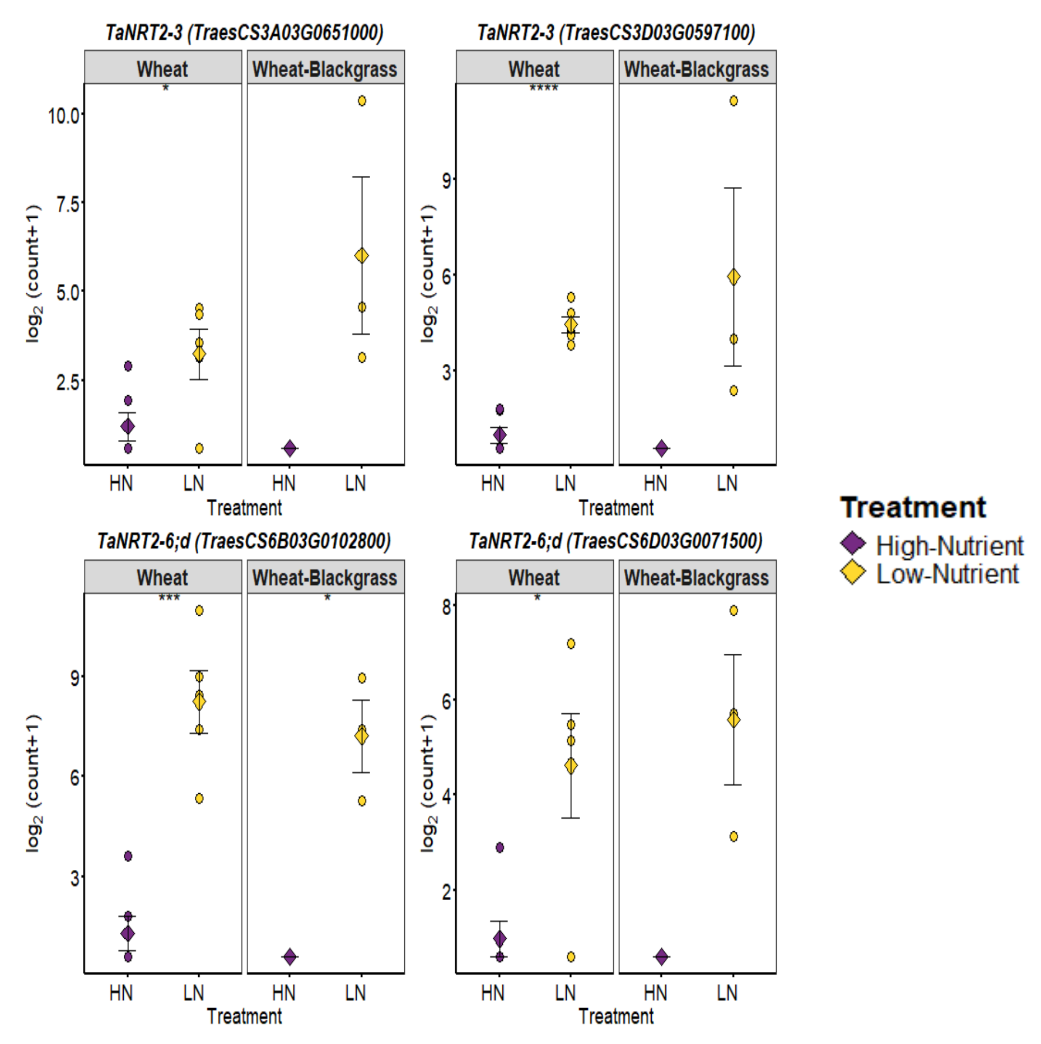

Supplementary Figure 4. LOW NUTRIENT CONDITIONS AFFECTED THE DIFFERENTIAL EXPRESSION OF WHEAT NITRATE TRANSPORTER 2 FAMILY MEMBERS. NORMALISED COUNTS EXPRESSED AS LOG_2_(COUNT+1), WITH STUDENT’S T-TEST CALCULATED BETWEEN HN (PURPLE) AND LN (YELLOW) SAMPLES FOR WHEAT ALONE (W1) AND WHeat-blackgrass (WBg) conditions. NUMBER OF SAMPLES WAS 6 HN W1, 4 LN W1, 5 HN WBG, 3 LN WBG.

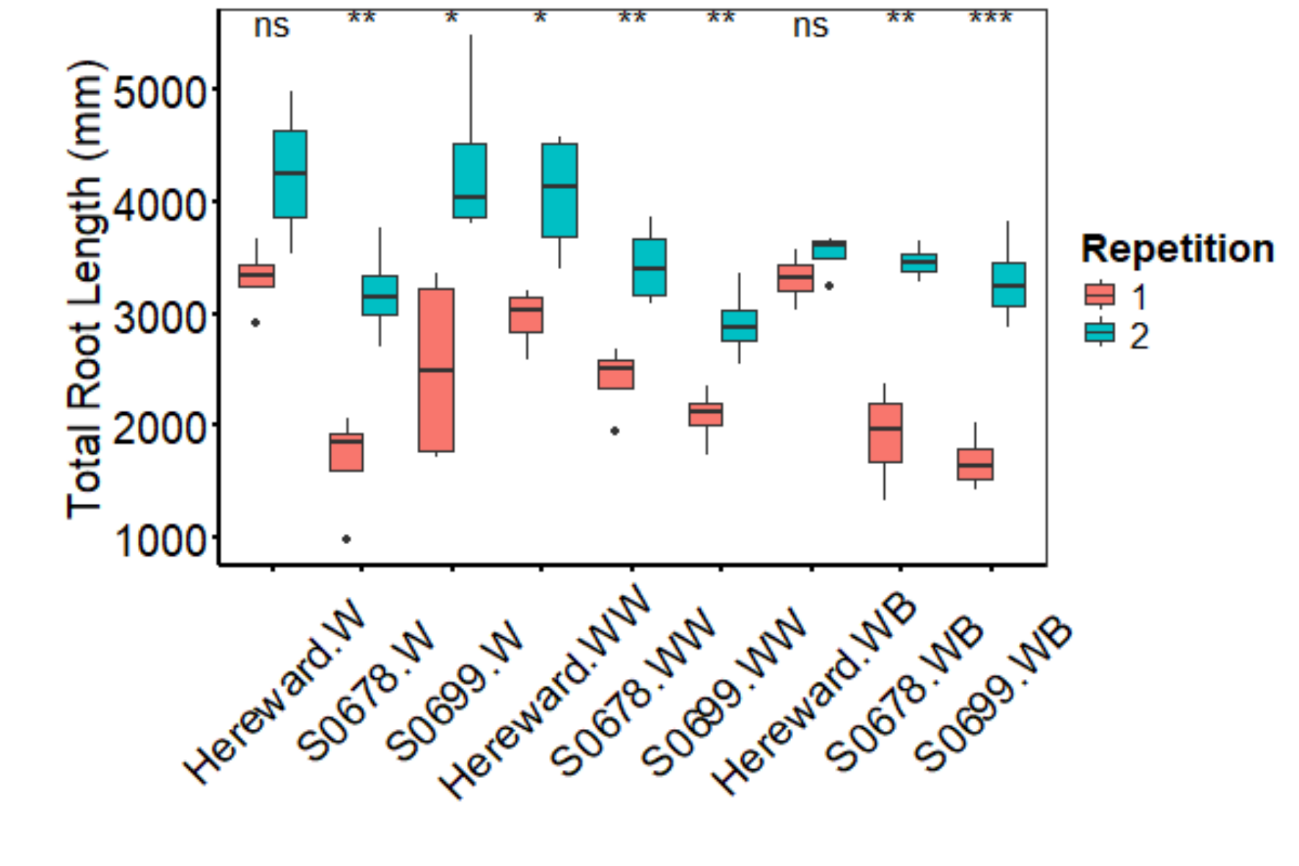

Supplementary Figure 5. Batch effect present in total root length between first and second repetition. Neighbouring setups were wheat alone (W), wheat:wheat (WW), and wheat:blackgrass (WB), while varieties were Hereward, S0678, and S0699. First repetition (1, in light red) and second repetition (2, in light blue) were compared using Student’s t-test at p < 0.05. Number of samples was 8 per setup per variety. Data are mean and 95% confidence intervals.

Supplementary Table 1. List of 57 putative weed-interference genes in wheat exclusively under High-Nutrient conditions. Gene ids correspond to RefSeq v2.1 ensembl gene ids.

| **Gene ID (RefSeq v2.1)** | | |
| --- | --- | --- |
| TraesCS1A03G0408500 | TraesCS2D03G0421600 | TraesCS5D03G0806000 |
| TraesCS1A03G1053000 | TraesCS2D03G1020700 | TraesCS5D03G0806300 |
| TraesCS1B03G0041100 | TraesCS2D03G1136900 | TraesCS5D03G0807800 |
| TraesCS1B03G1083400 | TraesCS2D03G1137300 | TraesCS5D03G0808100 |
| TraesCS1B03G1248100 | TraesCS2D03G1313300 | TraesCS6A03G0555800 |
| TraesCS1D03G0013000 | TraesCS2D03G1313700 | TraesCS6A03G0996600 |
| TraesCS1D03G0036500 | TraesCS3A03G0086600 | TraesCS6A03G1035800 |
| TraesCS1D03G0036700 | TraesCS3A03G0633400 | TraesCS6B03G0151700 |
| TraesCS1D03G0898400 | TraesCS3B03G1214200 | TraesCS6D03G0027400 |
| TraesCS2A03G0163000 | TraesCS3D03G0144500 | TraesCS6D03G0472300 |
| TraesCS2A03G0746600 | TraesCS3D03G0947600 | TraesCS6D03G0884400 |
| TraesCS2A03G0896000 | TraesCS4A03G0503700 | TraesCS7A03G0072800 |
| TraesCS2A03G1077300 | TraesCS4A03G0726000 | TraesCS7A03G0145300 |
| TraesCS2A03G1175800 | TraesCS4D03G0682000 | TraesCS7A03G1312700 |
| TraesCS2A03G1256800 | TraesCS5A03G0713600 | TraesCS7A03G1312800 |
| TraesCS2A03G1331600 | TraesCS5A03G0969600 | TraesCS7B03G0193600 |
| TraesCS2B03G0449400 | TraesCS5B03G0753300 | TraesCS7B03G1092000 |
| TraesCS2B03G1486000 | TraesCS5B03G0886500 | TraesCS7B03G1092100 |
| TraesCS2D03G0095500 | TraesCS5D03G0027100 | TraesCS7D03G0343600 |

**SUPPLEMENTARY** **TABLE 2. CHEMICAL PROPERTIES FOR 12X HOAGLAND’S MODIFIED SOLUTION.** CHEMICAL COMPOSITION LISTS COMPOUND NAME, FORMULA, AND MOLARITY (MM).

| **Chemical compound: formula** | **Molarity (mM)** |
| --- | --- |
| Potassium Phosphate: KH_2_PO_4_ | 1 |
| Potassium Nitrate: KNO_3_ | 4.5 |
| Calcium Nitrate Tetrahydrate: Ca(NO_3_)_2_, 4H_2_O | 0.75 |
| Magnesium Sulphate Heptahydrate: MgSO_4_, 7H_2_O | 2 |
| Calcium Chloride Dihydrate: CaCl_2_, 2H_2_O | 2.75 |
| Potassium Chloride: KCl | 0.5 |
| Ammonium Nitrate: NH_4_NO_3_ | 3 |
| Boric Acid: H_3_BO_3_ | 0.01 |
| Zinc Chloride: ZnCl_2_ | 0.0007 |
| Copper Chloride Dihydrate: CuCl_2_, 2H_2_O | 0.0004 |
| Manganese Chloride Tetrahydrate: MnCl_2_, 4H_2_O | 0.0045 |
| Molybdenum Trioxide: MoO_3_ | 0.0002 |
| Cobaltous Chloride Hexahydrate: CoCl_2_.6H_2_O | 0.00017 |
| EDTA Iron (III) sodium salt: EDFS-Fe | 0.05 |

**SUPPLEMENTARY** **TABLE 3. STATISTICAL ANALYSIS OF RAW RNA-SEQ DATA SAMPLES.** HN = HIGH-NUTRIENT, LN = LOW-NUTRIENT TREATMENT; W1 = WHEAT ALONE, WBG = WHEAT NEIGHBOURED BY BLACKGRASS SETUP. NT = NUTRIENT TREATMENT, AND NS = NEIGHBOURING SETUP. M = MILLION.

| **Sample** | **NT** | **NS** | **Reads (M)** | **Alignment Rate (%)** | **Assignment**  **Reads (M)** | **Assignment Rate (%)** |
| --- | --- | --- | --- | --- | --- | --- |
| Hn_W1_1 | HN | W1 | 38.5 | 91.8 | 63.0 | 76.1 |
| Hn_W1_2 | HN | W1 | 45.4 | 91.7 | 73.7 | 75.8 |
| Hn_W1_3 | HN | W1 | 41.3 | 91.6 | 43.7 | 75.8 |
| Hn_W1_4 | HN | W1 | 60.6 | 91.0 | 88.3 | 67.9 |
| Hn_W1_5 | HN | W1 | 47.8 | 91.9 | 80.0 | 78.0 |
| Hn_W1_6 | HN | W1 | 46.0 | 91.6 | 75.1 | 76.1 |
| HN_WBg_1 | HN | WBg | 80.1 | 91.5 | 124.1 | 72.3 |
| HN_WBg_2 | HN | WBg | 44.5 | 91.5 | 68.9 | 72.3 |
| HN_WBg_3 | HN | WBg | 43.5 | 90.4 | 70.1 | 75.6 |
| HN_WBg_4 | HN | WBg | 48.8 | 92.1 | 84.4 | 81.4 |
| LN_W1_1 | LN | W1 | 51.7 | 91.5 | 85.0 | 76.8 |
| LN_W1_2 | LN | W1 | 51.0 | 92.0 | 85.2 | 77.9 |
| LN_W1_3 | LN | W1 | 42.6 | 91.6 | 71.9 | 78.5 |
| LN_W1_4 | LN | W1 | 55.9 | 92.0 | 95.2 | 79.8 |
| LN_W1_5 | LN | W1 | 43.0 | 91.7 | 71.0 | 77.1 |
| LN_WBg_1 | LN | WBg | 43.6 | 91.7 | 70.6 | 75.9 |
| LN_WBg_2 | LN | WBg | 47.0 | 91.7 | 76.6 | 76.3 |
| LN_WBg_3 | LN | WBg | 51.1 | 91.6 | 81.0 | 74.2 |

**SUPPLEMENTARY** **TABLE 4. PHENOTYPING EXPERIMENT, BATCH EFFECT BEFORE AND AFTER FITTING A LINEAR MIXED-EFFECTS MODEL.** LIKELIHOOD RATIO TEST (BEFORE MODEL; P<0.05) AND STUDENT’S T-TEST (AFTER MODEL; P>0.05) WERE PERFORMED.

| **Trait** | **Likelihood ratio test** | **Student’s *t-*test** |
| --- | --- | --- |
| Total Root Length | 7.39e-14 | 0.92 |
| Seminal Root Length | 4.87e-01 | 0.49 |
| Lateral Root Length | 1.52e-15 | 0.92 |
| Root Depth | 2.86e-03 | 0.77 |
| Maximum Root Width | 1 | 0.87 |
| Average Root Diameter | 1.47e-27 | 0.96 |
| Root Surface Area | 9.23e-23 | 0.95 |
| Seminal Root Number | 1 | 0.64 |
